# Structural diversity and evolution of prokaryotic vaults

**DOI:** 10.64898/2026.12.07.772015

**Authors:** Sania Mancer, Michael P. Andreas, Sarah Burris-Hiday, Rachel Edwards, Tobias W. Giessen

**Affiliations:** Department of Biological Chemistry, University of Michigan; Ann Arbor, 48109, USA

**Author notes:** These authors contributed equally (Sania Mancer, Michael P. Andreas).

## Abstract

Vaults are enigmatic protein complexes with elaborate protein shells, but their structural diversity and evolutionary origins remain poorly understood. We identify major vault protein (MVP) homologs across 44 prokaryotic phyla. Cryo-electron microscopy reveals eight assemblies formed by four bacterial proteins with five, six, seven, or nine repeat domains. A conserved scaffold generates distinct shell geometries, including alternative assemblies of the same protein and half vaults associated with membrane-like material. A bacterial nine-repeat vault reproduces the 78-subunit organization and cap symmetry of mammalian vaults. Phylogenetic analyses place bacterial and eukaryotic nine-repeat proteins in a shared lineage, and ancestral reconstructions favor expansion from shorter-repeat precursors. These findings connect the diversification of the modular MVP scaffold to the emergence of the canonical eukaryotic vault architecture.

---

Vaults are megadalton-sized macromolecular complexes with an elaborate architecture and unresolved evolutionary history. First isolated from rat liver extracts in 1986, mammalian vaults form hollow, barrel-shaped compartments reminiscent of their eponymous counterparts in gothic architecture. Eukaryotic vaults are approximately 65-70 nm long and 40 nm wide (*1–3*). Their shell is built from 78 major vault protein (MVP) protomers that form two 39-subunit halves joined at a central waist (*2*). Each MVP contains nine N-terminal repeat domains (R domains) that form the barrel wall, followed by an SPFH (stomatin, prohibitin, flotillin, and HflK/C) shoulder domain, an extended cap helix, and a C-terminal cap region. Recent structures of human and rabbit vaults reveal that the 39-fold organization of each half-barrel transitions to 13-fold symmetry at the cap, with three neighboring MVP subunits adopting distinct C-terminal conformations (*4, 5*). While traditionally described as exhibiting D39 symmetry, these new structural insights define mammalian vault shells as having D13 overall symmetry. While MVPs are sufficient to assemble vault-like particles when heterologously produced, native mammalian vaults also contain luminal small noncoding vault RNAs, the ADP-ribosyltransferase PARP4, and telomerase-associated protein 1 (TEP1) (*6–10*).

A broad range of cellular activities has been linked to vaults or their components including multidrug resistance in cancer cells, growth factor signaling, autophagy, various transport processes, and epithelial defense against bacterial infection (*11–18*). However, how the assembled vault shell contributes to these processes, and whether they reflect a shared physiological role, remain unresolved. Intriguingly, mice lacking MVP, PARP4, or vault RNA can develop without major overt abnormalities under the conditions examined, although loss of MVP compromises resistance to pulmonary bacterial infection (*14, 19–21*).

MVP homologs occur across widely separated eukaryotic lineages, including animals, amoebozoans, and diverse protists, but are noticeably absent from fungi, plants, and several model organisms, including *Saccharomyces cerevisiae*, *Drosophila melanogaster*, and *Caenorhabditis elegans* (*22*). Comparative sequence and structural analyses have proposed the presence of MVP in the last eukaryotic common ancestor, followed by independent losses across multiple lineages (*22*). Computational studies have also identified putative MVP homologs in bacteria, archaea, and bacteriophages, suggesting a deeper evolutionary history across domains of life (*22–28*). Recent reports have shown that bacterial and bacteriophage MVPs can assemble into vault-like particles (*29, 30*). Earlier studies considered eukaryote-to-bacterium horizontal transfer for some homologs, while other analyses proposed bacterial precursors for eukaryotic vaults (*22–24*).

Despite recent structural advances, how natural variation in MVP repeat architecture translates into distinct vault assemblies remains poorly understood. It is also unclear how this diversity relates to the emergence of the canonical nine-repeat eukaryotic vault. Resolving these relationships is essential to connect the molecular principles of vault assembly with the evolutionary diversification of this protein organelle family.

Here, we identify a curated set of 658 prokaryotic MVP homologs and structurally characterize four bacterial MVPs containing five, six, seven, or nine N-terminal repeats. We determine eight structures of vault-like assemblies, revealing full vaults and half vaults with distinct stoichiometries, cap organizations, and waist arrangements. The five- and seven-repeat proteins each exhibit multiple assembly states, highlighting bacterial MVP assembly polymorphisms. A bacterial nine-repeat protein recapitulates the 78-subunit organization and three-conformer cap of mammalian vaults. Comparative structural analyses identify how conserved repeat cores, altered protomer placement, and terminal conformations contribute to these different architectures. The five-repeat half vaults additionally expose an N-terminal rim associated with membrane-like material, linking architectural diversification to altered interaction surfaces. Phylogenetic and ancestral-state analyses place bacterial and eukaryotic nine-repeat proteins in a shared lineage and favor a seven-repeat precursor, supporting expansion of a shorter-repeat scaffold as a route to the canonical nine-repeat vault. Together, our findings define conserved assembly principles across a diverse family of protein organelles and connect prokaryotic vault diversification to the evolutionary emergence of the canonical eukaryotic vault architecture.

## Results

### Prokaryotic MVP homologs are widespread and span four repeat architectures

To survey the diversity of MVP homologs outside eukaryotes, we assembled a curated and diverse collection of 658 prokaryotic MVP homologs via iterative BLAST searches, comprising 645 bacterial and 13 archaeal sequences distributed across 39 bacterial and five archaeal phyla (Fig. 1, A to C). The observed MVP homolog distribution reveals a broader prokaryotic context for the MVP protein family so far primarily characterized via eukaryotic vaults. Prokaryotic MVP homologs retain the characteristic repeat-shoulder-cap organization but span four repeat architectures (Fig. 1D). We identified 68 five-repeat (5R), 20 six-repeat (6R), 495 seven-repeat (7R), and 75 nine-repeat (9R) proteins. All four classes occur in bacteria, and the archaeal subset includes both 5R and 7R proteins. Thus, 583 of the 658 recovered homologs (88.6%) contain fewer than nine repeats. The nine-repeat organization of canonical eukaryotic MVPs therefore exists alongside a substantially larger collection of shorter-repeat prokaryotic homologs, providing natural variation with which to examine how the MVP scaffold may support different assembly states.

**Fig. 1.**
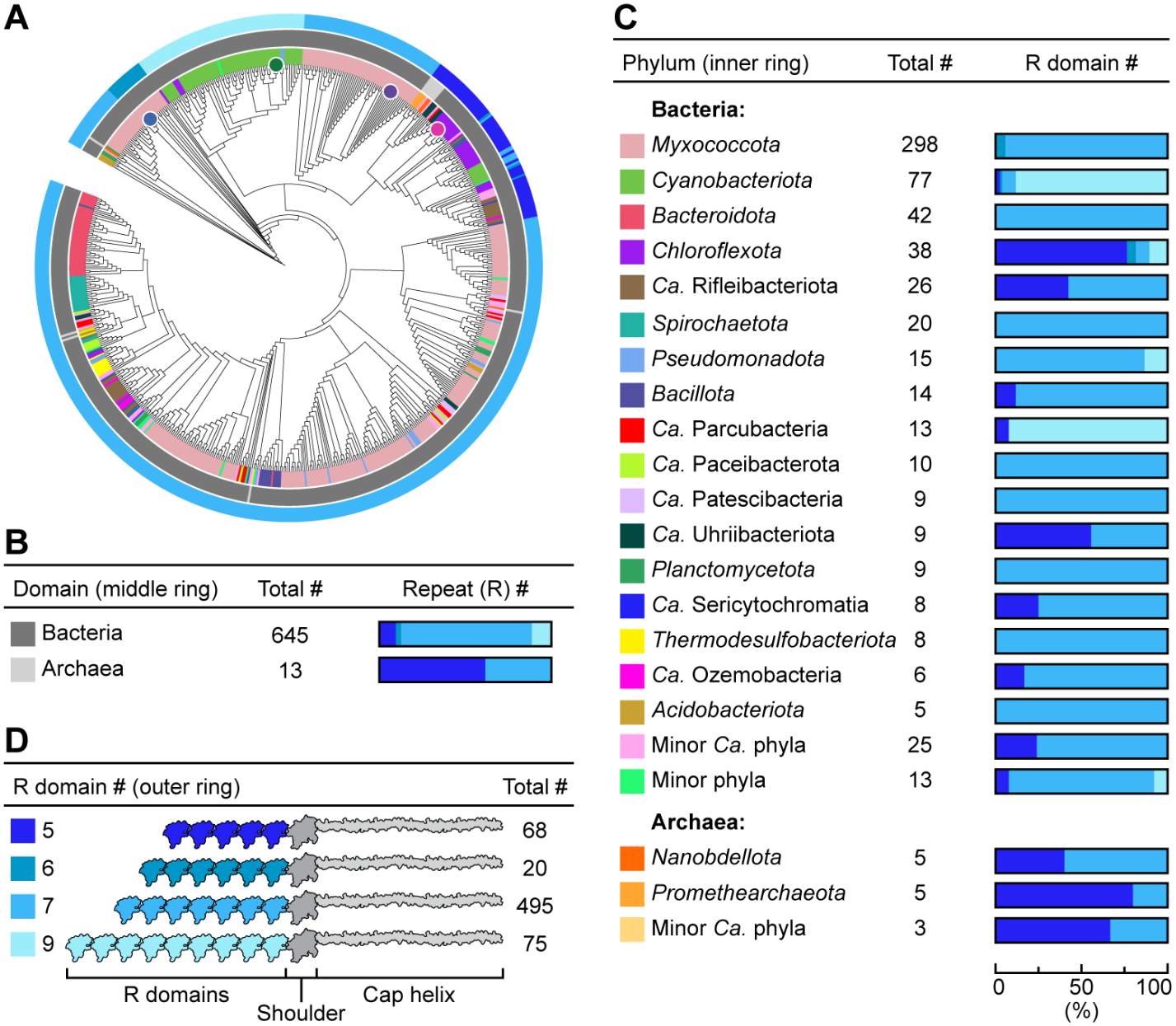
Distribution and repeat diversity of prokaryotic MVP homologs. (**A**) Unrooted phylogenetic tree of 658 identified prokaryotic MVP homologs highlighting their distribution across bacteria and archaea (middle ring), phylum membership (inner ring), and MVP repeat domain number (outer ring). Circles at branch tips highlight the four proteins characterized in this study: *Herpetosiphon aurantiacus* (5R, pink), *Polyangiaceae* bacterium (6R, blue), *Corallococcus coralloides* (7R, purple), and *Microcoleus* sp. SU_5_3 (9R, green). (**B**) Number of MVP homologs found in bacteria and archaea and repeat number distribution within each domain. R: repeat domain. (**C**) Homolog counts and repeat number distributions by phylum; less represented phyla are grouped as indicated. Percentages are within each displayed taxonomic group. *Ca*.: *Candidatus*. (**D**) Domain organization and counts of the four identified repeat classes. Schematics distinguish the N-terminal repeat array, shoulder domain, and C-terminal cap helix.

### Different repeat architectures yield diverse vault assemblies

To determine how different repeat architectures influence particle assembly, we selected one bacterial representative from each repeat class: *Herpetosiphon aurantiacus* (5R | Ha), a *Polyangiaceae* bacterium (6R | Pb), *Corallococcus coralloides* (7R | Cc), and *Microcoleus* sp. SU_5_3 (9R | Ms). All four proteins were successfully heterologously produced and purified for structural characterization via single particle cryo-electron microscopy (cryo-EM) (fig. S1 and table S1). Cryo-EM analysis revealed that all four proteins preserve the basic organization of the MVP protomer: tandem repeats form the barrel wall, the shoulder redirects the chain toward the pole, and the C-terminal helical region converges toward the particle axis (Fig. 2 and fig. S2). Within this shared organization, the bacterial 9R | Ms protein forms a 78-subunit vault with 39 protomers per half and overall D13 symmetry. Its 69.4-nm height and 41.7-nm maximum width closely resemble mammalian vaults (Fig. 2, A and B, and figs. S3 and S4) (*2, 4, 5*). The correspondence includes the subunit count, the three-conformer cap arrangement, and the overall symmetry, establishing a bacterial counterpart of the canonical mammalian architecture beyond a resemblance in overall shape.

**Fig. 2.**
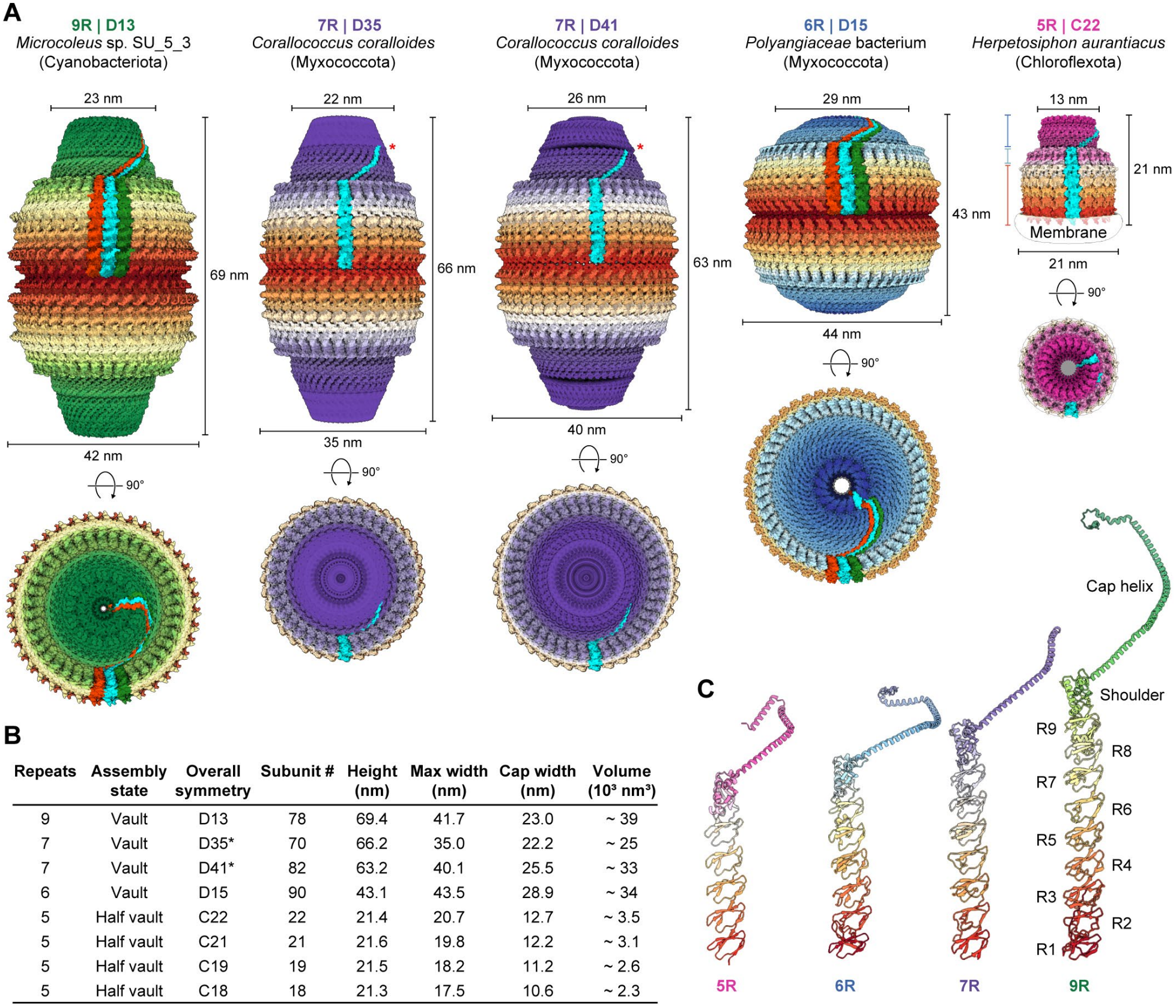
Organization and structural diversity of bacterial vaults. (**A**) Side and top views of five vault assemblies formed by four bacterial MVPs. Surface models are colored by axial position. Repeat numbers (9R: green, 7R: purple, 6R: blue, and 5R: pink) and overall symmetry are highlighted. Representative asymmetric units (ASUs) based on the obtained structural data for each vault type are shown; 9R: 3 subunits (A: orange, B: cyan, C: green), 7R: 1 subunit (A: cyan), 6R: 3 subunits (A: orange, B: cyan, C: green), 5R: 1 subunit (A: cyan). Red asterisks mark the endpoints of the 7R structural models based on interpretable cryo-EM density. The top of the 7R vault caps is shown as cryo-EM density. The 5R system assembles into a range of likely membrane-interacting half vaults. One representative 5R half vault is shown with C22 symmetry. (**B**) Table summarizing the properties of all vault assemblies characterized in this study. Asterisks indicate symmetry based on the barrel alone. (**C**) Structures of the four MVP protomers illustrate the common organization of tandem repeat, shoulder, and cap helix domains. The 7R D35 protomer is shown. Domains are labelled: R, repeat domain, Shoulder: shoulder domain, Cap helix: cap helix domain.

The 7R | Cc sample exhibited substantial heterogeneity with at least four distinct vault-like assemblies present as suggested by 2D class averages (fig. S5, A to C). Two vault states containing 35 or 41 protomers per half, corresponding to 70 or 82 protomers in the full vaults could be structurally characterized (Fig. 2, A and B, and figs. S5 and S6). They measure 66.2 by 35.0 nm and 63.2 by 40.1 nm, respectively. The D35 state is therefore taller and narrower than D41 despite their identical MVP repeat number and sequence. Both approach the height of the 9R | Cc particle while using fewer repeat domains, indicating that repeat count alone does not specify particle dimensions. Because the distal 7R caps extend beyond the modeled residues, cap symmetry could not be determined with D35 and D41 denoting the resolved barrel organization.

The 6R | Pb sample contained highly homogeneous particles that form a 90-subunit vault with 45 protomers per half and overall D15 organization (Fig. 2, A and B, and fig. S7). At 43.1 nm high and 43.5 nm wide, it is substantially shorter than the 9R particle but slightly wider, and accommodates more protomers despite its shorter repeat array. This results in an almost spherical silhouette for the 6R particle, distinctly different from the canonical vault shape.

The 5R | Ha sample also exhibited substantial heterogeneity and appeared to contain particles associated with membrane-like material and preparations purified with and without detergent differed in morphology (fig. S8). In the absence of detergent, half vaults that differed in circumference and shape were found to associate with co-purifying membrane material whereas the addition of detergent resulted in the formation of heterogeneous paired half vaults connected by an apparent membrane-like waist density. We resolved the structures of four distinct 5R half vault assembly states with C18, C19, C21, and C22 symmetry (figs. S9 to S11). The majority C22 state measures 21.4 by 20.7 nm (Fig. 2, A and B). All 5R half vault assemblies retain the vaulted shell while exposing an open N-terminal rim that interacts with the apparent membrane-like material.

Together, the four investigated MVPs yield eight assembly states, spanning full vaults and half vaults with different heights, widths, and protomer numbers (Figs. 2B and tables S2 to S7). The natural MVP repeat series examined here highlights that axial dimensions and circumferential stoichiometry need not change together across MVP homologs. Shorter repeat arrays support both compact half vaults and broad, high-stoichiometry full vaults. The general MVP domain organization (Fig. 2C), repeats-shoulder-cap, therefore, allows the formation of structurally highly diverse particle architectures and symmetries beyond the canonical nine-repeat geometry.

### Alternative protomer packing accommodates multiple assembly stoichiometries

Comparisons between repeat classes combine differences in MVP domain architecture with differences in sequence. The observed alternative 7R and 5R states provide a complementary comparison in which the sequence is unchanged, allowing us to examine how protomer conformation and packing accommodate different particle stoichiometries (Fig. 3). In the 7R system, increasing the protomer count per half vault from 35 to 41 reduces the nominal angular increment between neighboring protomers from 10.29° to 8.78° and increases particle diameter from 35.1 to 40.1 nm (Fig. 3A). Protomers nevertheless retain the same overall fold, with a whole-protomer C_α_ RMSD of 2.85 Å across 619 matched positions.

**Fig. 3.**
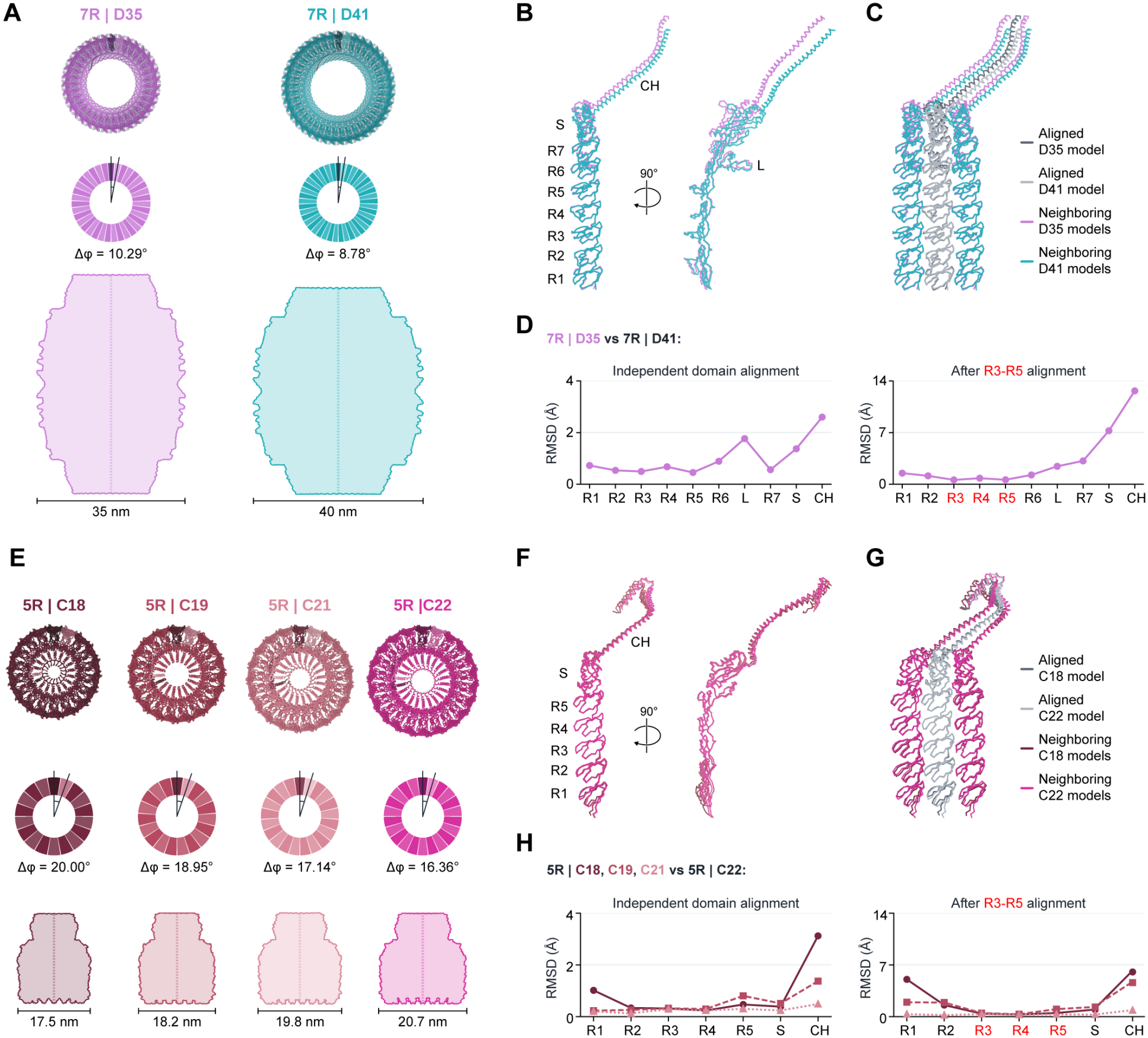
Assembly polymorphism of 7R and 5R bacterial vault assemblies. (**A**) Top views, angular-spacing schematics, and side silhouettes of 7R | D35 and 7R | D41. The near half is colored and the far half shown in gray. Adjacent near-half protomers are highlighted. Unmodelled 7R caps are omitted. (**B**) 7R | D35 and 7R | D41 protomer overlays after structurally aligning R3-R5. S: shoulder domain; CH: modeled cap-helical region; L: R6-R7 loop. (**C**) Three-protomer sectors of 7R vaults after structurally aligning only the central protomer’s R3-R5 domains and applying the same transformation to its neighbors. (**D**) C_α_ RMSD values between 7R | D35 and 7R | D41 protomers after independent regional domain alignments (left) or after aligning the core R3-R5 domains (right). Independent domain fits remove domain displacement and rotation while aligned R3-R5 comparisons retain these differences as well as intra-domain deformations. (**E**) Corresponding top views, angular-spacing schematics, and side silhouettes of 5R | C18, 5R | C19, 5R | C21, and 5R | C22 half-vaults. (**F**) Structural alignment of all four 5R protomers. (**G**) Three-protomer sectors of 5R | C18 and 5R | C22 after structurally aligning R3-R5 as in (C). (**H**) C_α_ RMSD values of 5R | C18, 5R | C19, and 5R | C21 relative to 5R | C22, calculated as in (D).

To distinguish changes within a given domain from changes in its placement in the context of the assembled particle, we compared independent regional structural domain alignments with aligning protomers at their central R3-R5 domains. Independent domain alignment removes the relative translation and rotation of the fitted region while the R3-R5 core comparison retains those differences. In the 7R system, shoulder RMSD increases from 1.37 Å after an independent fit to 7.25 Å after R3-R5 alignment, while the corresponding cap-helical values are 2.60 and 12.65 Å (Fig. 3, B to D). Thus, much of the observed differences at the poles reflect altered placement relative to the central R3-R5 repeats rather than substantial changes in regional domain conformation. Overlays of three-protomer sectors, using only the central protomer to define the alignment, further reveal altered neighbor placement as the shell circumference changes (Fig. 3C).

The four 5R half vault structures show that stoichiometry variation can occur with little change in particle height. From C18 to C22, the diameter increases from 17.54 to 20.74 nm, whereas heights across all four states remain between 21.27 and 21.62 nm (Fig. 3E). Moreover, C21 and C22 protomers align at a whole-protomer RMSD of 0.42 Å across 443 matched C_α_ positions, highlighting that a different subunit count can be accommodated with little change in the modeled protomer fold.

The larger C18/C22 protomer difference is unevenly distributed along the chain. Their R3-R5 domains align at 0.41 Å RMSD, and the shoulder remains close to this core, with RMSDs of 0.38 Å after an independent fit and 0.94 Å after R3-R5 alignment. Larger differences occur at the N-terminal rim (R1) and cap-helical region. The corresponding values are 1.01 vs 5.04 Å for R1 and 3.12 vs 6.04 Å for the cap-helical region (Fig. 3, F to H). Whereas the 7R comparison reveals substantial shoulder and cap displacement relative to the R3-R5 barrel core, the 5R shoulder remains comparatively conserved in placement. Alternative stoichiometries are therefore accommodated by different distributions of conformational adjustments in MVP protomers between the 7R and 5R assemblies.

### Divergent cap and waist architectures diversify bacterial vault assemblies

Changes in barrel stoichiometry must also be accommodated at the poles, where neighboring protomers converge toward the particle axis. Mammalian vaults address this geometric constraint through three conformations of the same MVP sequence, connecting a 39-protomer half barrel to a cap with 13-fold symmetry (*4, 5*). The bacterial 9R particle preserves this organization while the 6R vault connects 45 barrel-forming protomers to a 15-fold cap, following a conceptually similar strategy with three distinct MVP cap conformers (Fig. 4A). Together with the 48-to-16 organization recently reported for a bacterial six-repeat half vault (*30*), these structures show that three-conformer caps can operate at different absolute protomer counts. The 5R C22 half vault instead retains one conformer per cyclic asymmetric unit (ASU), demonstrating that the three-conformer arrangement is not a universal requirement for the assembly of vault-like particles.

**Fig. 4.**
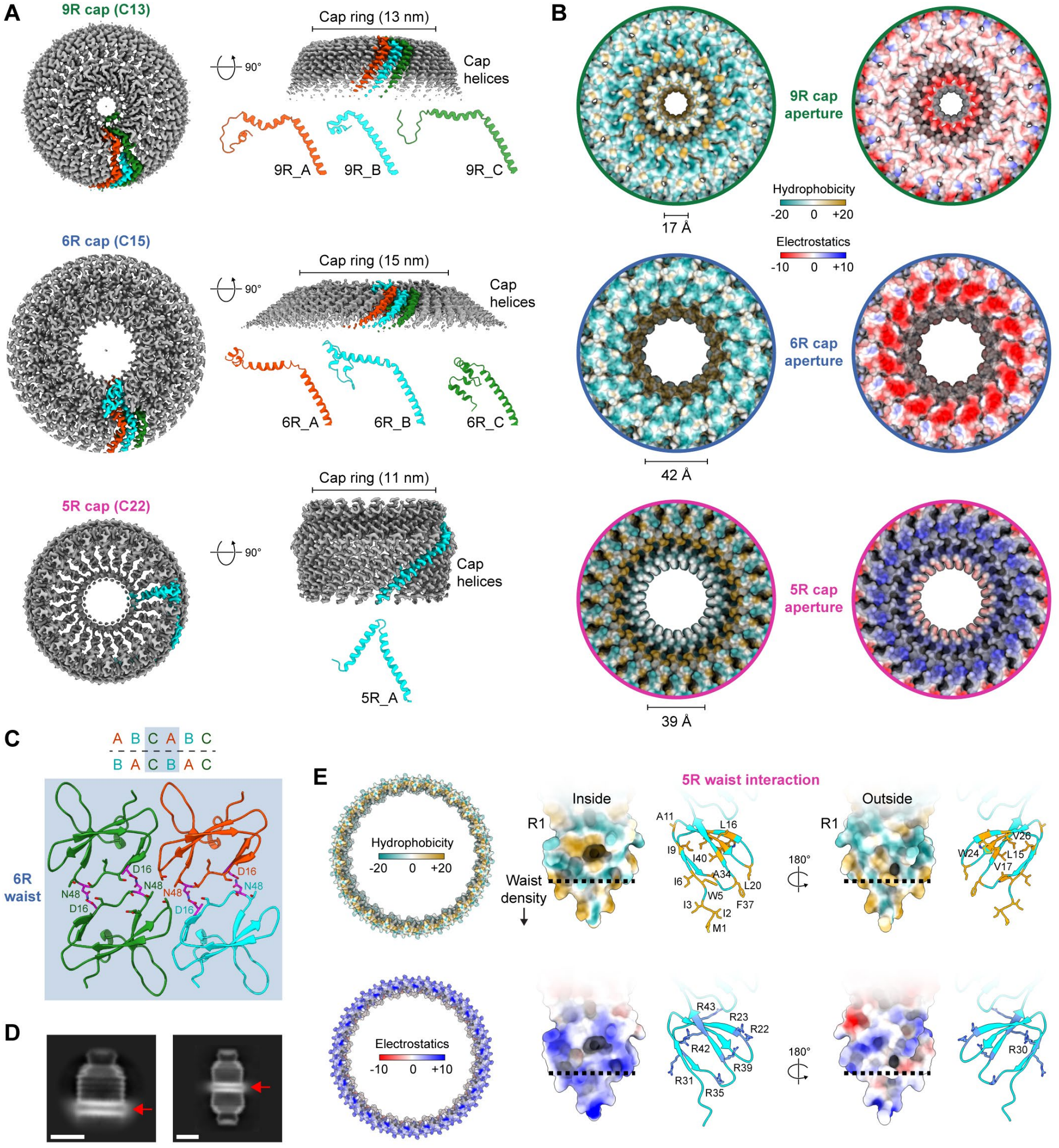
Cap and waist organization distinguish bacterial vault architectures. (**A**) Cryo-EM maps of the 9R (top), 6R (middle), and 5R (bottom) cap regions exhibiting C13, C15, and C22 symmetry, respectively. Top views (left) and side views (right) are shown. ASU subunits are highlighted and shown individually in ribbon representation (9R: 3 subunits: 9R_A, 9R_B and 9R_C; 6R: 3 subunits: 6R_A, 6R_B, and 6R_C; 5R: 1 subunit: 5R_A). (**B**) Experimentally observed resolvable cap apertures of the 9R (top), 6R (middle), and 5R (bottom) vault assemblies shown as surfaces colored by hydrophobicity (left) and electrostatic potential (right). Model-bounded aperture diameters are indicated. Unmodelled C-terminal segments may alter the effective apertures. (**C**) The non-staggered 6R waist interaction between half vaults is shown. The register schematic identifies opposing A-B and C-C protomers. R1 domains of the respective protomers are shown as ribbon (6R_A: orange, 6R_B: cyan, and 6R_C: green). Repeating electrostatic interactions between D16 and N48 implicated in interface formation are shown in stick (pink). (**D**) Representative 2D class averages of single (left) and paired (right) 5R | C22 half vaults with waist-associated density (red arrows). Scale bars: 10 nm. (**E**) 5R waist-associated density interaction analysis. N-terminal R1 domain rings of the 5R | C22 half vault are shown as surfaces colored by hydrophobicity and electrostatic potential (left). Single N-terminal R1 domain of the 5R | C22 assembly, viewed from the lumen and exterior, shown as hydrophobicity and electrostatic potential surface (right). Hydrophobic (orange) and positively charged (blue) residues are highlighted as sticks. Dashed lines mark the approximate waist-associated density boundary.

Cap geometry also varies beyond ASU composition and rotational periodicity. The resolved cap apertures of the 9R, 6R, and 5R assemblies measure approximately 17, 42, and 39 Å, respectively (Fig. 4B). Although the 6R and 9R particles have similar overall widths, the 6R cap opening is approximately 2.5-fold wider. Conversely, the much narrower 5R half vault has an opening similar in size to that of the 6R vault. Pole aperture therefore does not simply scale with particle diameter. Our measurements describe the openings bounded by the resolved models and unmodeled terminal segments may alter the effective molecular size of cap apertures. The three resolved cap apertures are neutral to negatively charged immediately outside the opening and the transition to the particle lumen is mostly lined with hydrophobic residues (Fig. 4B).

The N-terminal repeats, specifically R1, form the interface between half vaults. This region mediates half vault association in mammalian particles and has been implicated in dynamic vault opening and half vault exchange (*31–33*). The bacterial 9R and both 7R assemblies preserve a staggered waist register, similar to eukaryotic vaults, whereas the 6R halves meet in a non-staggered aligned register (Fig. 4C and fig. S12). Full vault formation is therefore compatible with more than one arrangement of the N-terminal waist interface. Waist interaction in the 6R system is mediated by repeating electrostatic interactions, including residues D16 and N48. Eukaryotic vault waist interactions are similarly mediated by ionizable residues and electrostatic interactions (*31, 33*).

5R half vaults show different N-terminal interactions. Single half vaults carry density at the exposed rim, and paired particles contain two half-vaults separated by a disk-like region (Fig. 4D). Hydrophobic and basic residues occupy the R1 surface near the boundary of this membrane-like material, providing a plausible chemical basis for association with lipids (Fig. 4E). All structurally determined 5R assemblies exhibit this feature (fig. S13). R1 domains in the other characterized bacterial systems are substantially less hydrophobic and less positively charged. Together with the detergent-dependent morphology of 5R preparations, these observations are consistent with 5R lipid association. Across our characterized vault assemblies, the N-terminal repeat surface thus participates in staggered or aligned R1 domain contacts, or remains exposed in half vaults associated with membrane-like material.

### Structural and phylogenetic comparisons favor a shorter-repeat precursor to canonical vaults

The bacterial 9R particle provides a structural connection to mammalian vaults, but preservation of the assembly does not necessitate identical internal and external surface properties. Comparison with human MVP reveals a recognizable internal final-repeat keyhole loop, involved in NAD^+^ and ADP binding in human vaults, alongside variation in external projections and their nominal sequence charges (Fig. 5A) (*34*). The external R3 loop contains 32 residues in bacterial 9R MVP, compared with 16 in human MVP, and extends 23.6 rather than 13.4 Å beyond its repeat surface. Yet, the surrounding repeats align at 0.59 Å RMSD with the external loops excluded (fig. S14A). Substantial external surface elaboration can therefore occur on a closely conserved structural framework. While the internal keyhole loop is strongly conserved across all characterized bacterial vaults, substantial variability in internal and external loops, connecting repeat domains, can be observed, suggesting diverse surface properties across vault classes.

**Fig. 5.**
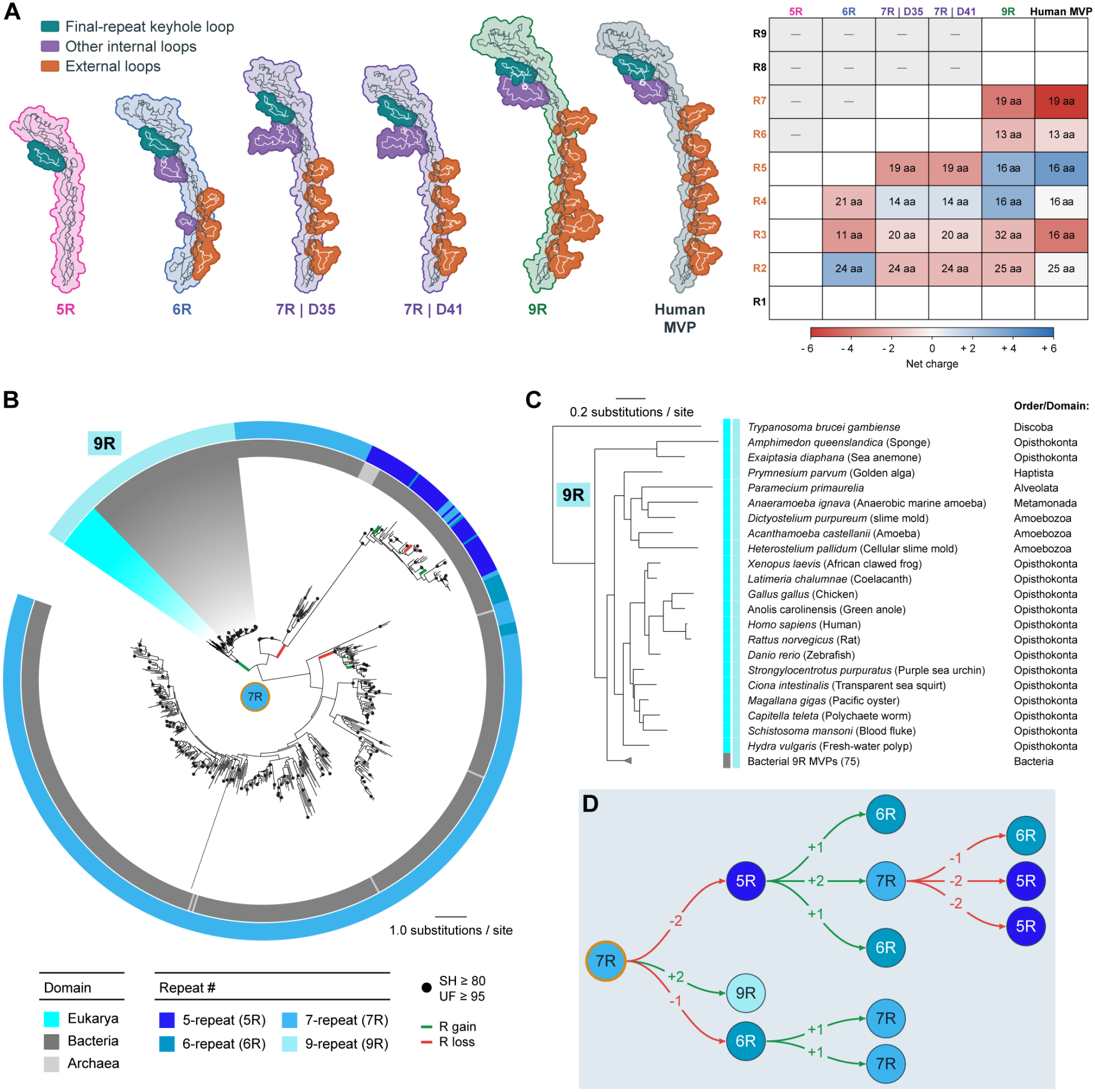
Structural and phylogenetic evidence for vault evolution across domains of life. (**A**) Divergent and conserved external and internal loops in bacterial vaults are highlighted (left). For visual clarity, only the barrel and shoulder domains are shown. A human MVP subunit is presented for comparison (PDB ID: 9MXH). The matrix (right) gives lengths of the indicated external loops and their nominal net charges. Gray cells mark repeat domains absent from a given architecture. Unfilled cells have no loops longer than 10 residues. R: repeat domain. aa: amino acid residues. (**B**) Midpoint-rooted maximum-likelihood phylogeny of 680 MVP sequences (658 prokaryotic and 22 eukaryotic homologs spanning all major eukaryotic clades/orders), inferred from 164 aligned positions spanning the shoulder and adjacent repeat domain under the LG+C20+F+G4 model. Inner and outer annotation rings indicate taxonomic domain and repeat number, respectively. Black dots indicate branches with SH-aLRT support ≥ 80% and ultrafast bootstrap support ≥ 95%, each assessed with 1,000 replicates. Green and red branches mark inferred increases and decreases in repeat number under unordered equal-cost parsimony. The displayed root is assigned 7R, and this topology requires 11 state changes. Eukaryotic and prokaryotic 9R MVPs are highlighted. (**C**) 9R subtree extracted from the phylogeny shown in (B), retaining its branch lengths, topology, and root orientation. All 22 sampled eukaryotic homologs are shown individually while the 75 bacterial homologs are collapsed into a single clade. (**D**) Schematic of the repeat-number history reconstructed in (B). Each arrow represents one inferred character-state change; green and red indicate increases and decreases, and numerical labels specify the net change in repeat number. Root-state and directional inferences are conditional on the rooting, phylogenetic model, taxon sample, and transition-cost scheme (fig. S16).

In the NAD-binding pocket of human MVP, R504 and K506 correspond to K540 and K542 in bacterial 9R MVP, whereas R511 corresponds to I547 (fig. S14, B to D) (*34*). The bacterial protein therefore retains basic residues at two positions while replacing another ligand-contact residue with a hydrophobic side chain. While the keyhole loops of the other bacterial MVPs maintain an overall positive charge, including some of the conserved basic residues, none of the systems contains a full set of NAD-contacting residues. This comparison identifies altered local chemistry within a eukaryotic vault ligand binding pocket and may suggest altered ligand binding behavior across bacterial vault assemblies.

To investigate the evolutionary relationships between prokaryotic MVPs, and to determine whether the architectural similarity between eukaryotic and bacterial 9R vaults was accompanied by a coherent sequence relationship, we carried out a phylogenetic analysis of 680 MVP homologs. 658 prokaryotic sequences and 22 eukaryotic representatives, spanning a wide range of eukaryotic clades, were selected. We used the shoulder and immediately preceding repeat, a homologous region shared across the four architectures, to construct a 164-position alignment. Maximum-likelihood analysis recovered all 97 sampled nine-repeat proteins, 75 bacterial and 22 eukaryotic, in a shared lineage (Fig. 5, B and C). Thus, the bacterial 9R structure is accompanied by a supported cross-domain sequence relationship.

We next reconstructed repeat-number history to distinguish expansion of shorter arrays from reduction of a nine-repeat precursor. Midpoint and minimum-variance rooting selected the same edge of the primary tree. Under unordered equal-cost parsimony, this topology yielded a uniquely optimal seven-repeat root and an 11-change history, including a single transition from seven to nine repeats (Fig. 5D). Other branches contain inferred one- or two-repeat increases and decreases among the shorter repeat arrays. The reconstruction therefore places the canonical nine-repeat organization as a derived architecture within the sampled MVP dataset.

The preference for a shorter-repeat precursor persisted more consistently than the assignment of one exact ancestral repeat count. Across 1,000 bootstrap topologies, seven repeats was uniquely optimal at the root in 66.0% of midpoint-rooted and 44.8% of minimum-variance-rooted reconstructions; nine repeats was admissible, including tied optima, in only 3.5% and 2.9%, respectively (fig. S15 and table S9). External SPFH outgroups produced incompatible roots, leaving the deepest history unresolved, but the two branch-length rooting procedures predominantly favored an ancestor with fewer than nine repeats.

Earlier analyses considered both eukaryote-to-bacterium transfer and bacterial precursors of vaults, while recent structural comparisons proposed that some shorter bacterial arrays reflect selective repeat loss relative to the mammalian reference (*22–24, 30*). Our reconstruction instead favors expansion on the lineage leading to nine-repeat MVPs, together with additional gains and losses elsewhere across the MVP family. In sum, the shared nine-repeat lineage of eukaryotic and bacterial MVPs and the reconstructed repeat history together support repeat expansion from a shorter-repeat scaffold as a route to the canonical nine-repeat vault architecture.

## Discussion

Our results highlight that vault architecture is broadly conserved across domains of life yet substantially more diverse than the so far observed structural conservation of the canonical eukaryotic vault implies (Fig. 1). The bacterial nine-repeat structure reported here provides a direct architectural bridge to mammalian vaults, reproducing their 78-subunit shell, 39-subunit halves, and 13-fold cap symmetry (Fig. 2) (*2, 4, 5*). Our findings reveal that this detailed architectonic nine-repeat correspondence occurs within a broader protein family whose shorter members form particles with different dimensions, stoichiometries, and assembly states.

Together, these findings connect the conserved organization of the mammalian vault to a broader diversity of vault-like protein assemblies and provide a structural foundation for understanding its evolutionary emergence.

We observed assembly polymorphism in two of the studied systems highlighting the intrinsic capability of one MVP scaffold to accommodate distinct assembly states (Fig. 3). The same seven-repeat bacterial MVP (7R | Cc) forms vaults with 35 or 41 protomers per half, while a bacterial five-repeat MVP (5R | Ha) supports four distinct half vault stoichiometries. Across these states, the central repeat fold and local packing distances remain similar as neighboring subunit orientations and terminal regions adjust. In the five-repeat series, substantial changes in diameter occur with little change in height, demonstrating that a fixed repeat architecture can support multiple circumferential arrangements. A single MVP can thus encode a range of compatible shell geometries.

The caps show how conformational diversity within the C-termini of MVPs organizes the poles of different vault assemblies (Fig. 4, A and B). Three C-terminal protomer conformations connect 39- and 45-subunit halves to 13- and 15-fold caps, respectively. Together with the 48-to-16 arrangement reported previously (*30*), these structures establish a recurring assembly solution across different shell stoichiometries. The single-conformer caps of the four five-repeat particles provide an alternative solution. Thus, vault diversification involves changes in how the shell terminates as well as how its body expands, allowing related scaffolds to produce distinct geometries.

Variation at the N-terminal rim extends this diversity to the waist interface. Bacterial nine- and seven-repeat halves meet in a staggered register, recapitulating eukaryotic waist interactions, whereas six-repeat halves form a non-staggered aligned waist interface (Fig. 4C and fig S12). The five-repeat particles associate with membrane-like material at their exposed rim, where hydrophobic and basic residues create a surface compatible with lipid interaction (Fig. 4, D and E and fig S13). Recently, assembled eukaryotic vaults were found to also associate with membranes inside cells, however, not at their waist but near the shoulder domain (*35*). The functional implications of this observation are currently unresolved. Of relevance, non-vault SPFH proteins can form membrane-associated cages resembling half vaults, with anchoring mechanisms that include N-terminal transmembrane helices in erlins and prohibitins and lipidated hydrophobic surfaces in flotillins (*36, 37*). In contrast, membrane association of the bacterial 5R half vault was not anticipated from its repeat-shoulder-cap architecture. In the 5R assembly, the membrane-like material contacts the hydrophobic and basic R1 rim directly, implicating the vault repeat scaffold itself in membrane engagement. This reveals an unexpected extension of MVP repeat function, extending it from barrel assembly to likely association with a lipid interface.

Our comparison of internal and external loops highlights substantial diversity in vault surface properties (Fig. 5A). Expanded loops, altered charge, and substitutions in the mammalian NAD-binding pocket (*34*) change the molecular surfaces presented by bacterial vault assemblies. These observations may suggest that the conserved MVP fold and domain organization are needed for compartment assembly, while variation in exposed surfaces provides opportunities to diversify molecular partners and cellular roles across different organisms.

Our evolutionary analyses support repeat expansion as a route to the canonical nine-repeat architecture observed in eukaryotes (Fig. 5, B to D). Shorter repeat arrays predominate among the sampled bacterial and archaeal MVP homologs, whereas bacterial and eukaryotic nine-repeat proteins occupy a shared lineage. Ancestral-state reconstruction favors a shorter precursor, with the primary reconstruction identifying a seven-repeat ancestor and a single expansion to nine repeats. This interpretation contrasts with previous analyses framed around repeat loss relative to mammalian MVP (*30*). It places shorter architectures within the diversity from which the nine-repeat form emerged, with additional gains and losses generating the repeat organizations found today. The bacterial nine-repeat structure supplies the corresponding architectural link with the organization characteristic of mammalian vaults retained within this broader prokaryotic diversity.

Our findings also expand the structural basis for vault engineering. Our structures identify circumferential packing, cap organization, and terminal interfaces as features available for redesign. More broadly, vault diversification illustrates how substantial architectural change can arise through both repeat expansion, altering the MVP building block, and adaptable MVP packing that reshapes overall compartment geometry. The canonical eukaryotic vault thus emerges as a specialized outcome of this broader architectural plasticity, linking the evolution of a protein organelle to the diversification of a single modular protein scaffold.

## Acknowledgments

Research reported in this publication was supported by the University of Michigan Cryo-EM Facility (U-M Cryo-EM). U-M Cryo-EM is grateful for support from the U-M Life Sciences Institute and the U-M Biosciences Initiative. Molecular graphics and analyses performed with UCSF ChimeraX, developed by the Resource for Biocomputing, Visualization, and Informatics at the University of California, San Francisco, with support from National Institutes of Health R01-GM129325 and the Office of Cyber Infrastructure and Computational Biology, National Institute of Allergy and Infectious Diseases.

## Author contributions

Conceptualization: TWG, SM, MPA

Methodology: TWG, SM, MPA

Investigation: TWG, SM, MPA, SBH, RE

Visualization: TWG, SM, MPA

Funding acquisition: TWG, SM

Project administration: TWG

Supervision: TWG

Writing – original draft: TWG

Writing – review & editing: SM, MPA

## Data, code, and materials availability

The cryo-EM maps and structural models have been deposited and are publicly available in the Electron Microscopy Data Bank (5R: EMD-90469 (C22), EMD-90467 (C22), EMD-90468 (C22), EMD-90472 (C21), EMD-90471 (C19), EMD-90470 (C18); 6R: EMD-90466, EMD-90465, EMD-90464; 7R: EMD-90458 (D35), EMD-90460 (D41); 9R: EMD-90457, EMD-90452, EMD-90453, EMD-90454, EMD-90455, EMD-90456) and Protein Data Bank (5R: 40TM (C22), 40TS (C21), 40TR (C19), 40TQ (C18); 6R: 40TL; 7R: 40TF (D35), 40TH (D41); 9R: 40TE).

## Supplementary Materials

Materials and Methods

Figs. S1 to S15

Tables S1 to S9

Data S1

