## Supplementary Information for "Structural diversity and evolution of prokaryotic vaults"

Corresponding author: tgiessen@umich.edu

**The PDF file includes:**

Materials and Methods
Figs. S1 to S15
Tables S1 to S9
References (see main manuscript)

**Other Supplementary Materials for this manuscript include the following:**

Data S1

### Materials and Methods

#### Sequence collection, taxonomy, and repeat annotation

To assemble a curated set of prokaryotic MVPs, independent iterative BLAST searches against the nr database (default settings, excluding Eukarya and viruses; accessed: May 19, 2025) (*38-40*) were carried out using the following queries: H8MNI3 (*Corallococcus coralloides*), A1ZGE7 (*Microscilla marina*), H6L4P8 (*Saprospira grandis*), A9AUD4 (*Herpetosiphon aurantiacus*). Results with E-values between 0 and 1e-05 and a query coverage between 40 and 100 were retained. One additional rounds of blast searches with more divergent queries recovered in the previous round were carried out for all four searches (MBN1214227.1 (Promethearchaeota archaeon), RLB54826.1 (Deltaproteobacteria bacterium), MDF1660744.1 (Planctomycetota bacterium), HEC85880.1 (*Thioploca* sp. bacterium)). All hits were subsequently combined and de-replicated. Further, any fragments, metagenomic hits, environmental sample hits without a clear species annotation, and hits containing additional N- or C-terminal domains or membrane helices were removed to yield the final curated 658-sequence dataset. Repeat verification and annotation was carried out manually.

#### Molecular cloning

Expression plasmids for the 5R, 6R, 7R, and 9R bacterial vaults were constructed using *Escherichia coli* (*E. coli*) codon-optimized gene fragments synthesized by Twist Bioscience. Native protein sequences were used for 5R, 6R, and 7R vaults while an N-terminal $His_8$-tag was appended to the native 9R sequence via a short flexible linker coupled with a TEV protease cut site (table S1). The gene fragments were inserted into the MCS2 of the pETDuet-1 vector via Gibson Assembly (*41*) using complementary overlapping sequences. Gibson Assembly reactions (20 µL total volume) were incubated at 50°C for 20 min. *E. coli* BL21 (DE3) were transformed with assembly reaction mixtures via electroporation. Cells were plated on LB agar plates containing 100 µg/mL ampicillin and grown at 37°C for 18 h. Plasmid sequences were confirmed via whole-plasmid sequencing (Eurofins Genomics).

#### Protein production and purification

All bacterial vault production cultures were inoculated from overnight starter cultures and grown at 37°C, 220 rpm in 250 or 500 mL of LB medium with ampicillin (100 µg/mL). Cells were induced with 0.5 mM isopropyl-β-D-thiogalactopyranoside (IPTG) for the 5R, 6R, and 7R vaults or 0.1 mM IPTG for the 9R vault at $OD_{600}$ of 0.6 - 0.8 and thereafter grown at 18°C, 220 rpm, for 18 to 22 hours for protein overexpression. Cells were harvested by centrifugation at 10,000 g for 15 min at 4°C and stored at -20°C until further use.

For cell lysis, cell pellets were resuspended in lysis buffer (20 mM Tris, 150 mM NaCl, pH 7.5) and sonicated on ice for 3 minutes, power 80%, 10 sec ON, 20 sec OFF unless stated otherwise (Model 120 Sonic Dismembrator). The crude lysates were centrifuged at 10,000 g for 15 min at 4°C and the supernatant was collected for further purification. Samples were filtered through a 0.22 or 0.45 µm syringe filter (Corning, USA) and concentrated using Amicon 100 Ultra-15 centrifugal filters (Millipore).

Purification of the 5R bacterial half vaults: The cell pellet was resuspended with lysis buffer (20 mM Tris, 150 mM NaCl, pH 7.5) supplemented with 2 mM $MgCl_2$, 0.5 mg/mL lysozyme, 0.1% Triton X-100 (for samples used for structure determination), 150 mM KSCN and 2 µL of Benzonase, and incubated on ice for 10 min. Cells were sonicated 1 sec ON, 1 sec OFF for 3 minutes, power 80% (Model 120 Sonic Dismembrator). After centrifugation, the supernatant was brought to 20% ammonium sulfate saturation and was gently rocked at 4°C for 30 min. The sample was then pelleted at 10,000 g for 10 min, 4°C. The protein pellet was resuspended in 5 mL of lysis buffer, filtered, and loaded onto a Sephacryl S-500 size exclusion column (Cytiva) (S-500), and elution fractions containing the 5R protein were collected, concentrated, flash frozen in liquid nitrogen, and stored at -80°C until further use.

Purification of the 6R bacterial vault: Cells were resuspended in lysis buffer supplemented with 2 mM $MgCl_2$, 0.5 mg/mL lysozyme, 0.1% Triton X-100, 2 µL of Benzonase, and 5 mM ethylenediaminetetraacetic acid (EDTA). The sample was sonicated on ice for 3 minutes, power 80%, 10 sec ON, 20 sec OFF (Model 120 Sonic Dismembrator). After lysis and centrifugation, the supernatant was mixed with ammonium sulfate to 50% saturation and was gently rocked at 4°C for 30 min. The sample was then pelleted at 10,000 g for 10 min, 4°C. The pellet was then resuspended in 5 mL of lysis buffer and applied to an S-500 column. The elution fractions containing the 6R protein were collected and pooled, and 2 µL of Benzonase was added followed by sample dialysis against dialysis buffer (20 mM Tris, 20 mM NaCl, 1 mM DTT, 2 mM $MgCl_2$, pH 7.5) at 4°C for 22 hours under agitation. The resulting dialyzed sample was loaded onto a HiPrep DEAE FF 16/10 column (Cytiva) (DEAE). The 6R protein eluted in the flow-through, and fractions containing the 6R protein were pooled and concentrated. The sample was then loaded onto a Superose 6 Increase 10/300 GL (Cytiva) (S6) column in 20 mM HEPES, 150 mM NaCl, pH 7.6. The 6R protein eluted in the void volume and fractions were collected, concentrated, flash frozen in liquid nitrogen, and stored at -80°C until further use.

Purification of the 7R bacterial vaults: The 7R protein pellet was resuspended in lysis buffer supplemented with 2 mM $MgCl_2$, 0.5 mg/mL lysozyme, and 2 µL of Benzonase. The sample was sonicated on ice for 3 minutes, power 80%, 10 sec ON, 20 sec OFF (Model 120 Sonic Dismembrator). After centrifugation, the resulting supernatant was then loaded onto an S-500 column and the elution fractions containing the 7R protein were pooled. Pooled fractions were supplemented with 2 µL Benzonase and dialyzed against 20 mM Tris, 2 mM $MgCl_2$, pH 7.5 for 22 hours at 4°C under agitation. The dialyzed sample was loaded onto a DEAE column and the flow-through containing the 7R protein was collected, concentrated, and immediately used for subsequent experiments.

Purification of the 9R bacterial vault: The N-terminally His-tagged 9R protein was resuspended in Ni-NTA binding buffer (20 mM Tris, 300 mM NaCl, 20 mM imidazole, 10% glycerol, pH 8.0) with 2 mM $MgCl_2$ and 2 µL of Benzonase. Cells were lysed as described above, except sonication was performed at power 69%. After centrifugation, the supernatant was loaded onto a BioRad Econo Pac column loaded with 2 mL Ni-NTA resin (Fisher Scientific Inc.) by gravity flow. The 9R protein eluted in the flow-through. The sample-containing flow-through was collected, mixed with ammonium sulfate to 50% saturation and gently rocked for 30 min at 4°C. The sample was centrifuged at 13,000 g for 13 min at 4°C and the pellet containing the 9R protein was stored at -20°C until further use. The protein pellet was resuspended in 5 mL of lysis buffer and loaded onto an S-500 column and elution fractions were pooled and incubated with 2 mM $MgCl_2$ and 2µL Benzonase for 22 hours at 4°C. The sample was then loaded onto an S6 column and eluted in the void volume. To avoid nucleic acid interference with the $A_{280nm}$ readout, the protein sample was quantified using a bicinchoninic acid (BCA) (Thermo Scientific Pierce BCA Protein Assay Kit).

#### Negative stain transmission electron microscopy (TEM)

Protein samples were diluted to 0.1 mg/mL in buffer (20 mM Tris, 150 mM NaCl, pH 7.5) and 4 µL of sample was applied to freshly glow discharged (60 s, 5 mA, PELCO easiGlow) 200 mesh gold formvar/carbon square grids (EMS, Cat # FCF200-AU-EC). After 1 min, sample was blotted off the grid using Whatman filter paper. Grids were washed with 11.5 µL of distilled water, followed by two rounds of staining (5 s and 50 s) with 11.5 µL droplets of 0.75% (w/v) uranyl formate followed by blotting using Whatman filter paper. TEM micrographs were recorded using an FEI Tecnai 12 operating at 120 kV at the Life Sciences Institute at the University of Michigan.

#### Single particle cryo-electron microscopy (cryo-EM)

Sample preparation: Purified bacterial vault assemblies were concentrated (5R: 2 mg/mL, 6R: 1 mg/mL, 7R: 3 mg/mL, 9R: 0.5 mg/mL) and 3.5 µL of protein sample applied to freshly glow discharged grids (Quantifoil R1.2/1.3, 200 mesh). Grids were plunge frozen in liquid ethane using an FEI Vitrobot Mark IV (5R, 6R, 9R: 100% humidity, 22°C, blot force 5, blot time 4 seconds, wait time 30 s; 7R: 100% humidity, 22°C, blot force 20, blot time 4 seconds, wait time 30 s ). The grids were immediately clipped and stored in liquid nitrogen until data collection.

Data collection: Cryo-EM movies were collected using a ThermoFisher Scientific Titan Krios G3i cryo-electron microscope operating at 300 kV equipped with a Gatan K3 direct electron detector with a BioQuantum imaging filter. For the 5R sample, 6,602 movies were collected from a single grid using the SerialEM (*42, 43*) software package at a magnification of 105,000x, pixel size of 0.834 Å, defocus range of -0.8 µm to -1.8 µm, and a total dose of 54.60 $e^-/Å^2$. For the 6R sample, 5,182 movies were collected from a single grid using SerialEM at a magnification of 105,00x, pixel size of 0.834 Å, defocus range of -0.8 µm to -1.8 µm, and a total dose of 48.94 $e^-/Å^2$. For the 7R sample, 2,963 movies were collected from a single grid using SerialEM at a magnification of 105,00x, pixel size of 0.834 Å, defocus range of -0.8 µm to -1.8 µm, and a total dose of 50.06 $e^-/Å^2$. For the 9R sample, 21,765 movies were collected from a single grid using SerialEM at a magnification of 105,00x, pixel size of 0.834 Å, defocus range of -0.8 µm to -1.8 µm, and a total dose of 49.78 $e^-/Å^2$.

Data processing: CryoSPARC 5.1.2 (*44, 45*) was used to process the datasets.

5R processing (figs. S10 and S11): For the 5R sample, 6,602 movies were imported, motion corrected by patch motion correction, and the CTF fit was estimated using patch CTF estimation. Exposures with CTF fit resolutions worse than 7 Å were discarded from the dataset, resulting in 6,483 remaining movies. 250 particles were selected manually and used to create templates for template-based particle picking. Template picker was then used to select 177,691 particles, which were then extracted using a box size of 784 pixels and Fourier cropped to 480 pixels. Particles were subsequently sorted by five rounds of 2D classification, resulting in 66,605 remaining particles. An initial volume was created by ab-initio reconstruction using one class and D22 symmetry. The particles were then symmetry expanded in D1 to make se of both paired half vaults and re-extracted at the center of each half vault yielding 133,210 particles at a box size of 400 px. Three rounds of 2D classification then resulted in 106,492 particles. Subsequent ab-initio reconstruction with 8 classes and C22 symmetry imposed resulted in a majority class with 41,787 particles as well as three other interpretable classes that differed in barrel diameter. Heterogeneous refinement with 5 classes and C1 symmetry was then used to identify the symmetry of the selected ab-initio volumes and yielded C22 (41,787 particles), C21 (32,590 particles), C19 (9,173 particles, and C18 (4,548 particles) volumes. C18, C19, and C21 particle sets were then independently subjected to homogeneous refinements against the ab-initio maps with the respective symmetry imposed, per-particle defocus optimization, per-group CTF parameterization, and Ewald sphere correction enabled using a positive curvature sign, followed by local refinements using masks covering the full half vault particles and with appropriate symmetry imposed, resulting in final maps with 4.44 Å (C18), 3.63 Å (C19), and 3.06 Å (C21) resolution. The C22 particle set was also subjected to homogeneous refinement against the ab-initio maps with the respective symmetry imposed, per-particle defocus optimization, per-group CTF parameterization, and Ewald sphere correction enabled using a positive curvature sign, followed by one round of 2D classification yielding 35,343 particles. These particles were used for a local refinement with C22 symmetry imposed and utilizing a mask covering the complete half vault, yielding a final C22 half vault map at 3.38 Å resolution. To improve the density of R1-R3 repeats, a further C22 symmetry expansion was carried out resulting in 777,546 particles which were then used in a final C1 local refinement utilizing a single protomer mask that included all repeat domains and the shoulder domain yielding an improved single protomer map at 3.49 Å.

6R processing (fig. S7): For the 6R sample, 5,182 movies were imported, motion corrected by patch motion correction, and the CTF fit was estimated using patch CTF estimation. Exposures with CTF fit resolutions worse than 6 Å were discarded from the dataset, resulting in 5,179 remaining movies. 230 particles were selected manually and used to create templates for template-based particle picking. Template picker was then used to select 51,769 particles, which were then extracted using a box size of 684 pixels and Fourier cropped to 480 pixels. Particles were subsequently sorted by four rounds of 2D classification, resulting in 47,203 remaining particles. An initial volume was created by ab-initio reconstruction using three classes and C1 symmetry resulting in a majority class with 46,512 particles. These were then subjected to homogeneous refinement against the ab-initio map with D45 symmetry imposed, per-particle defocus optimization, per-group CTF parameterization, and Ewald sphere correction enabled using a positive curvature sign, yielding a final full vault map at 2.94 Å resolution. To resolve cap symmetry, particles were first symmetry expanded in D1 to give 93,024 particles, followed by center alignment to the top of the cap region and particle re-extraction, giving a set of 92,475 particles with a box size of 384 pixels now centered at the cap. A subsequent local refinement with C45 symmetry imposed yielded an initial cap map at 3.03 Å but with unresolved density close to the pole. Therefore, 3D classification with 3 classes and a filter resolution of 4 Å was carried out, followed by alignment of the three maps and a final local refinement with C15 symmetry imposed, yielding a cap map at 2.91 Å with resolved pole density.

7R processing (figs. S5 and S6): For the 7R sample, 2,963 movies were imported, motion corrected by patch motion correction, and the CTF fit was estimated using patch CTF estimation. For the 7R | D35 particle, 2,785 particles were selected manually and then extracted using a box size of 900 pixels and Fourier cropped to 540 pixels. Particles were subsequently sorted by one rounds of 2D classification, resulting in 1,005 remaining particles. Heterogeneous refinement with 2 classes and D39 symmetry imposed utilizing the rat vault map (EMD-13483) (*33*) as template volumes was then carried out. To find the symmetry yielding the best map quality, a homogeneous refinement screen with per-particle defocus optimization, per-group CTF parameterization, and Ewald sphere correction enabled using a negative curvature sign, was carried out spanning all dihedral symmetries between D30 and D45. The D35 refinement yielded the highest quality and most interpretable map at 4.8 Å resolution. A final non-uniform refinement then resulted in the final D35 map at 4.62 Å resolution (*46*). For the 7R | D41 particle, template-picking using templates based on the rat vault (EMD-13483) was carried out, resulting in 113, 349 particles. These were extracted with a box size of 960 pixels and Fourier cropped to 540 pixels. Particles were sorted via two rounds of 2D classification, giving 38,029 particles, followed by a four class heterogeneous refinement with D39 symmetry imposed. The majority class contained 16,063 particles which were further subjected to two rounds of 2D classification, yielding 13,288 particles. Another heterogeneous refinement with four classes and D39 symmetry removed additional bad particles to give a majority class containing 10,990 particles. These were then used for a homogeneous refinement with D39 symmetry, per-particle defocus optimization, per-group CTF parameterization, and Ewald sphere correction enabled using a negative curvature sign, giving a map at 8.78 Å resolution. A further round of heterogeneous refinement with four classes with D39 symmetry resulted in a class with 2,230 particles. These were then used for a homogeneous refinement screen (D30-D45) showing that D41 refinement yielded the highest quality and most interpretable final map with a resolution of 5.40 Å.

9R processing (figs. S3 and S4): For the 9R sample, 21,765 movies were imported, motion corrected by patch motion correction, and the CTF fit was estimated using patch CTF estimation. Exposures with CTF fit resolutions worse than 6 Å were discarded from the dataset, resulting in 20,107 remaining movies. 2150 particles were selected manually and used to create templates for template-based particle picking. Template picker was then used to select 286,070 particles, which were then extracted using a box size of 1024 pixels and Fourier cropped to 512 pixels. Particles were subsequently sorted by five rounds of 2D classification, resulting in 117,853 remaining particles. Two separate three class heterogeneous refinements in both C1 and D39 symmetry, were carried out using the rat vault map (EMD-13483) as input volumes. Using the particle sets tool, the intersection of both majority classes was determined, yielding 34,223 particles. These were then subjected to homogeneous refinement against the ab-initio map with D39 symmetry imposed, per-particle defocus optimization, per-group CTF parameterization, and Ewald sphere correction enabled using a positive curvature sign, yielding a full vault map at 6.17 Å resolution. Further rounds of heterogeneous refinements with four classes and C1 symmetry gave a final curated particle stack of 30,162 particles. These were then again subjected to homogeneous refinement against the ab-initio map with D39 symmetry imposed, per-particle defocus optimization, per-group CTF parameterization, and Ewald sphere correction enabled using a positive curvature sign, yielding a final full vault map at 6.01 Å resolution. Particles were then symmetry expanded in D1 yielding 60,324 particles. To determine cap symmetry, particles were re-centered using a cap mask, followed by re-extraction with a box size of 384 pixels, giving 59,993 particles. Local refinement with C39 symmetry imposed, followed by three class 3D classification at a filter resolution of 4 Å, and a final C13 local refinement yielded a final cap volume with resolved symmetry at 3.71 Å resolution. To improve cap helix map interpretability, D1 symmetry expanded particles were re-centered using a cap helix mask and re-extracted with a box size of 420 pixels yielding 60,320 particles. C39 local refinement resulted in a final cap helix map at 3.75 Å resolution. To generate a better quality half vault map, D1 expanded particles were re-centered using a half vault maks and re-extracted at a box size of 640 pixels and Fourier cropped to 480 pixels, yielding 60,318 particles. Local refinement in C39, followed by symmetry expansion in C39, yielding 2,352,402 particles, and C1 local refinement using a half vault mask, gave a final half vault map at a resolution of 4.26 Å. C39 expanded particles were also subjected to local refinement in C1 using a single protomer barrel mask resulting in a final protomer map at 3.58 Å resolution.

Construction of composite maps: Global and focused reconstructions were brought into a common coordinate system. Source maps and their masks were transformed together, and overlapping source contributions were normalized. The 5R | C22 composite map uses the half vault reconstruction as the baseline and the aligned focused-protomer reconstruction as the local source. The local source and mask were expanded to 22 C22-related positions after amplitude scaling, with normalized overlap weights. Local-source density extending beyond the baseline mask was retained. The 6R composite map combines the D45 full vault reconstruction with the C15 cap reconstruction in a D15 assembly frame. The 9R composite map combines the full vault D39 reference map, the half vault reconstruction, cap-helical reconstruction, and cap-top reconstruction. The focused-protomer map was incorporated using three seed positions expanded by the 26 D13 operations, giving 78 placements. Source density and envelopes were transformed together, and overlapping weights were normalized.

#### Atomic model building

For building models of vault assemblies, initial starting models for all bacterial MVP protomers were generated using AlphaFold3 (5R: A9AUD4, 6R: UPI002F8BDCB8, 7R: H8MNI3, 9R: UPI0018104AFF) (*47, 48*). Composite maps were used for model building and refinement for the following assemblies: 5R | C22, 6R, and 9R. Non-composite maps were used for 5R | C18, 5R | C19, 5R | C21, 7R | D35, and 7R | D41. All ASU protomer models were manually placed into maps using ChimeraX v.1.11.1 (5R: one protomer, 6R: three protomers, 7R: one protomer, 9R: three protoemrs) (*49, 50*), followed by the fit-in-map command. ASU models were manually refined against the density map using Coot v1.2 (*51, 52*). Phenix v2.0.5885 (*53, 54*) was then used to further refine the model by real-space refinement with three macrocycles, minimization_global enabled, local_grid_search enabled, and adp refinement enabled. NCS operators were identified from the maps using map_symmetry and applied to the model using apply_ncs to generate the respective vault assemblies. The BIOMT operators were identified using the find_ncs command on the NCS-expanded models and manually placed into the headers of the .pdb files. The final 5R C18, C19, C21, and C22 models extend over residues 1-447, 1-443, 1-451, and 1-447, respectively. The two 7R models contain residues 11-629. Their distal caps are not modeled. The 6R and 9R ASUs contain three unique chains each: 6R_A (1-632), 6R_B (1-651), 6R_C (1-640); 9R_A (1-872), 9R_B (1-849), 9R_C (1-868).

#### MVP phylogenetic inference and model comparison

Our 680-sequence analysis used the shoulder domain and immediately preceding repeat as a homologous region present in all four architectures (Data S1). Sequences were aligned with MAFFT v7 (L-INS-i) and trimmed with trimAl v1.5.1 (gap threshold: 0.9) to 164 amino-acid positions (*55, 56*). Repeat-number annotations were kept separate from tree inference. Maximum-likelihood analyses were performed with IQ-TREE v3.1.4 (*57*). ModelFinder selected Q.PFAM+R8 among its tested candidates (*58, 59*). A separately evaluated full LG+C20+F+G4 profile-mixture analysis had the lowest reported BIC among the completed comparisons and supplied the primary tree (*60, 61*). The analysis used the full mixture rather than a posterior mean site-frequency approximation. LG+G4 and Q.PFAM+R8 runs provided sensitivity comparisons (tables S8 and S9). Branch support used 1,000 ultrafast-bootstrap replicates with nearest-neighbor-interchange optimization and 1,000 SH-aLRT replicates (*62, 63*).

#### Rooting and repeat-number reconstruction

The primary tree was rooted by midpoint rooting, with equal-tip minimum-variance rooting used as an alternative branch-length procedure (*64*). Repeat number was treated as an unordered character with states 5, 6, 7, and 9. Each change between distinct states cost one, regardless of its magnitude.

Minimum costs and admissible ancestral-state assignments were computed using Sankoff dynamic programming, with minimum scores and root-state sets independently checked by Fitch parsimony (*65, 66*). The root state was not specified in advance. On the selected primary topology, both rooting methods choose the same edge, yielding a uniquely optimal 7R root and a unique 11-change assignment. Constraining that root to 5R, 6R, 7R, or 9R gives 12, 13, 11, or 12 changes. These conditional scores do not evaluate all possible root edges. An alternative cost scheme proportional to absolute repeat-number difference was used as a sensitivity analysis.

Each of the 1,000 saved primary bootstrap trees was independently rooted by each branch-length procedure and reconstructed using the same state-cost model. Categories distinguish uniquely optimal root states, ties, and unassigned cases. Percentages use all 1,000 trees as the denominator. “9R admissible” includes trees in which 9R ties with another root state. The 9R split frequency counts the bipartition separating all 97 nine-repeat sequences from the remaining MVPs. Bootstrap reconstruction frequencies describe sensitivity to sampled topologies under the specified procedure and are not Bayesian probabilities of an ancestral state.

#### SPFH reference and taxon-sampling sensitivity

A separate analysis tested 11 non-MVP SPFH references spanning HflK/C, QmcA, stomatin, flotillin, prohibitin, and erlin. Structural comparisons with the MVP shoulder used TM-align (*67*). A shared 109-position alignment was constructed while keeping the MVP block fixed, and LG+G4 analyses examined alternative reference subsets, starting trees, and omission of MVP MCL4208193.1.

An outgroup root was assigned only when a single edge separated all retained reference sequences from MVP, otherwise, the replicate was unassigned. This separation criterion is automatic for a single QmcA reference and does not establish the correctness of its attachment position. Reference families produced incompatible rooting outcomes, so no external root was adopted as established (fig. S15).

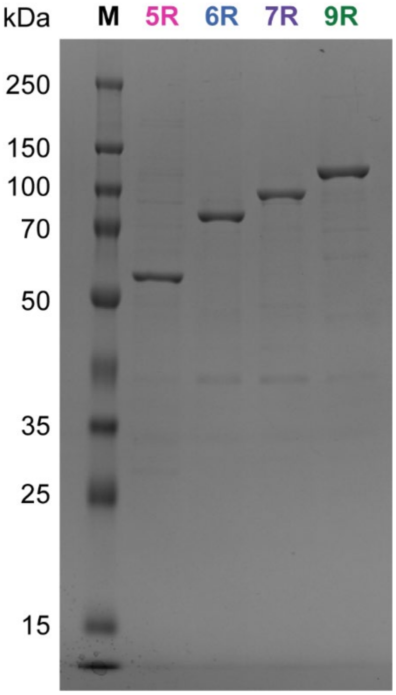

**Fig. S1.**

**SDS-PAGE gel of purified bacterial vaults.** 5R: 5-repeat *Herpetosiphon aurantiacus* MVP; 6R: 6-repeat *Polyangiaceae* bacterium MVP; 7R: 7-repeat *Corallococcus coralloides* MVP; 9R: 9-repeat *Microcoleus* sp. SU_5_3 MVP. M: molecular weight marker.

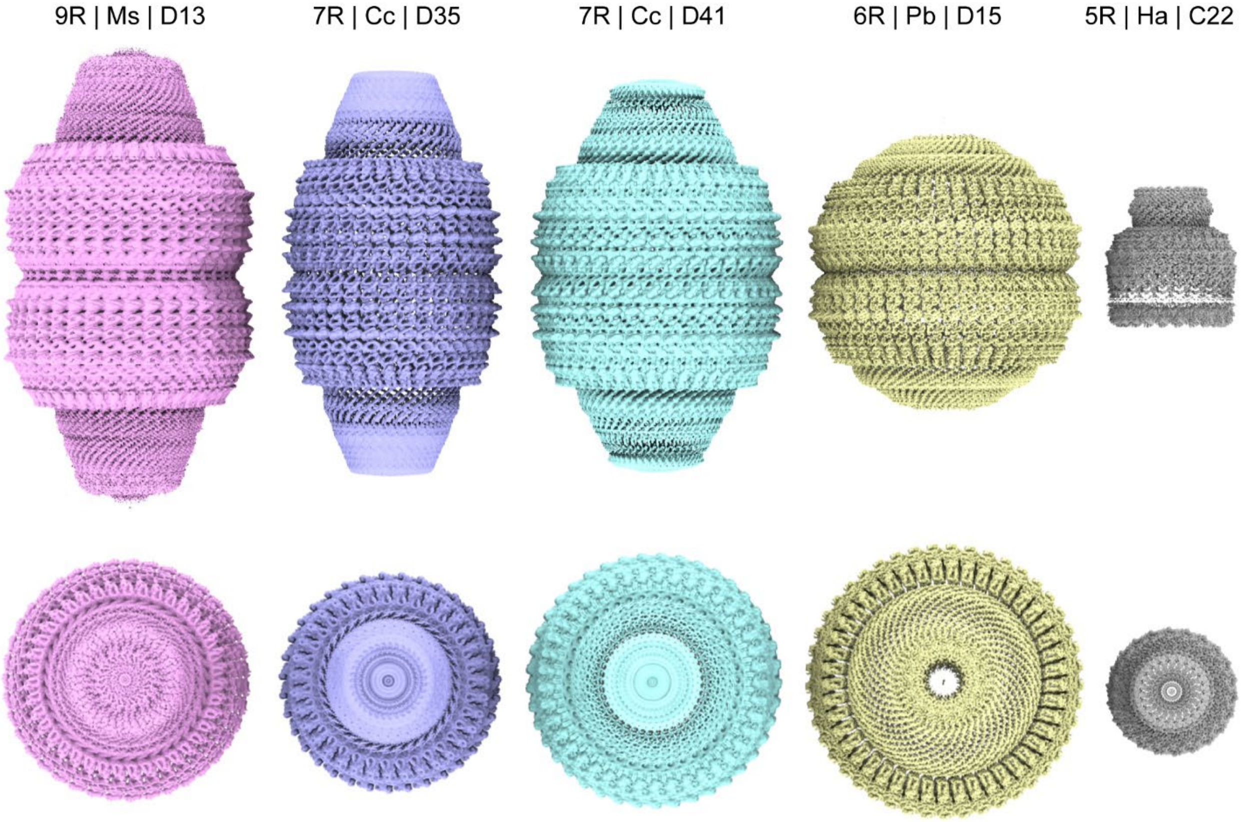

**Fig. S2.**

**Final maps used for model building.** Side (top) and axial (bottom) views are shown. Ms, *Microcoleus* sp. SU_5_3; Cc, *Corallococcus coralloides*; Pb, *Polyangiaceae* bacterium; Ha, *Herpetosiphon aurantiacus*. The 9R, 6R, and 5R representations combine regionally refined maps as described in the Methods.

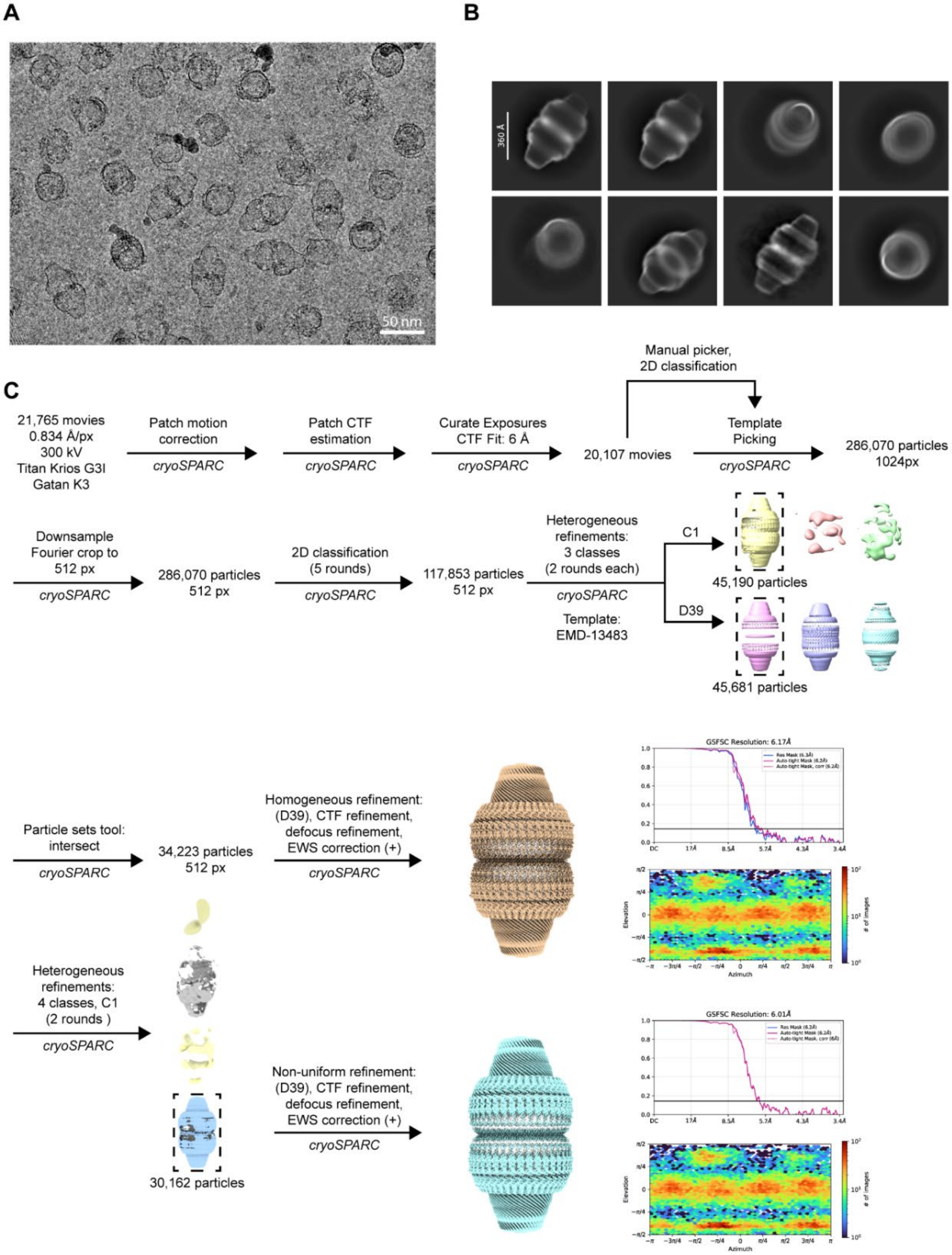

**Fig. S3.**

**Cryo-EM processing workflow for the 9R vault (Part 1/2).** (**A**) Representative micrograph. (**B**) Representative 2D class averages. (**C**) Cryo-EM processing workflow for the 9R vault (Part 1/2).

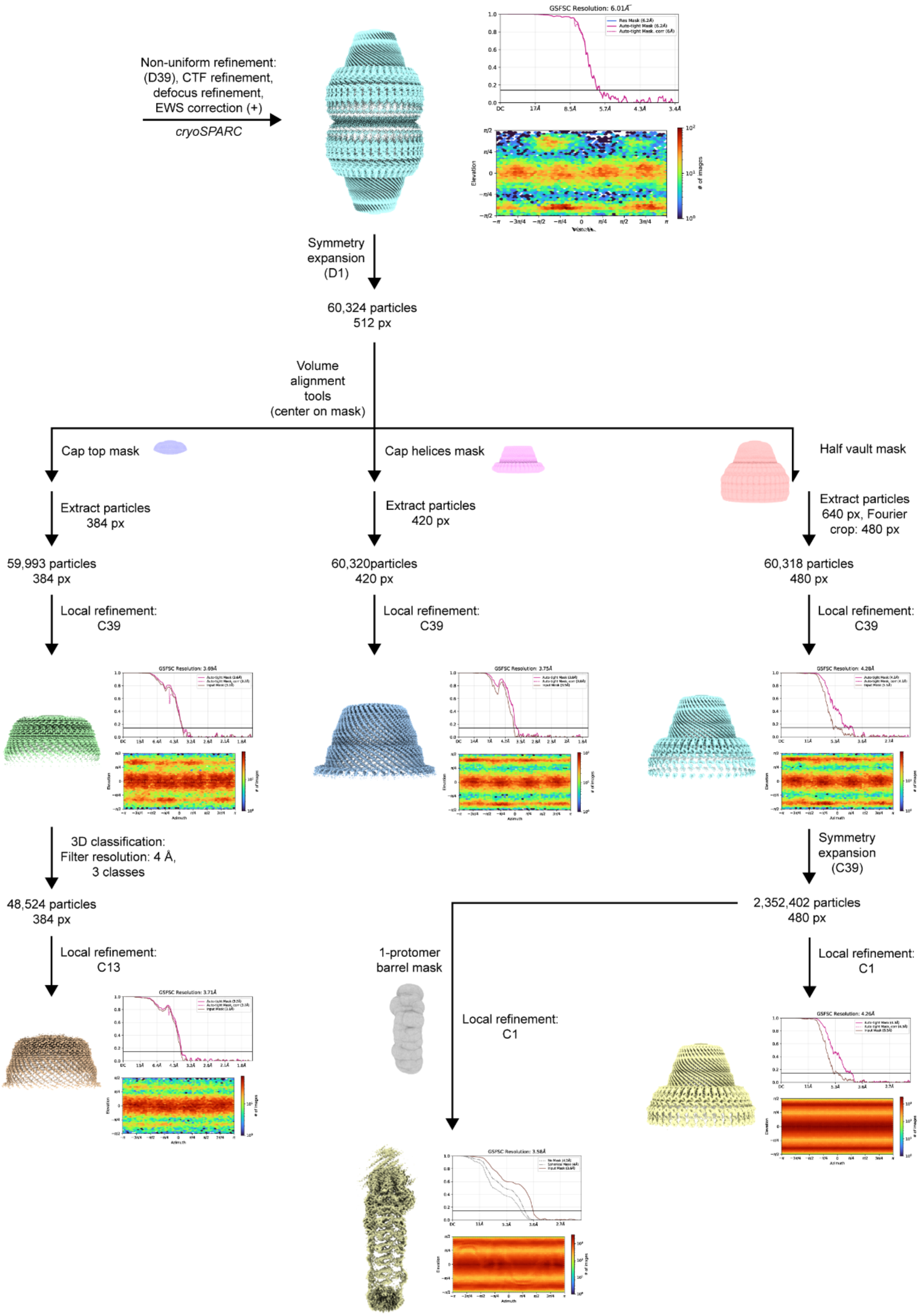

**Fig. S4.**

**Cryo-EM processing workflow for the 9R vault (Part 2/2).** Continuation of the cryo-EM processing workflow for the 9R vault (Part 2/2).

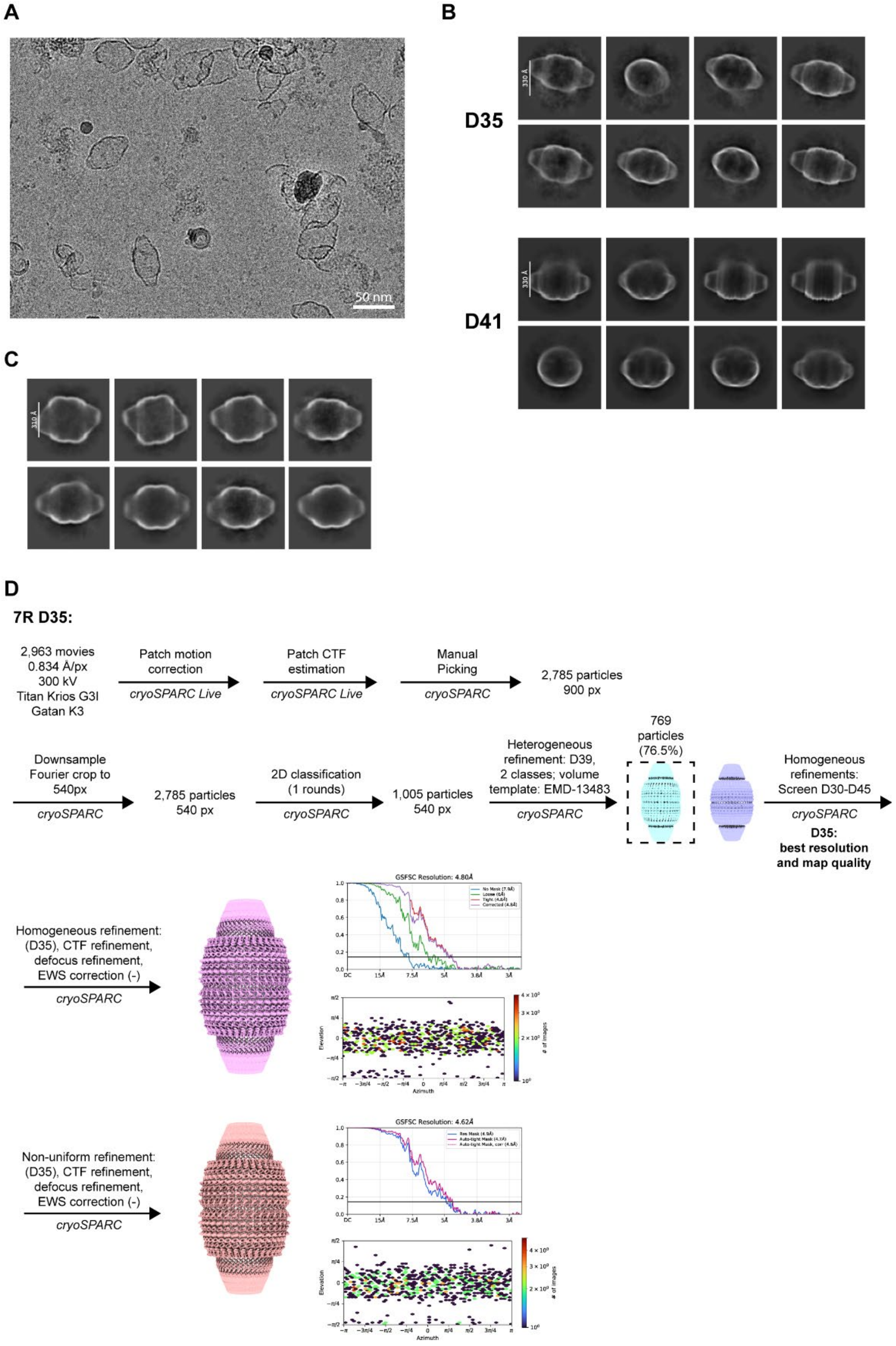

**Fig. S5.**

**Cryo-EM processing workflow for the 7R vaults (Part 1/2).** (**A**) Representative micrograph. (**B**) Representative 2D class averages of 7R | D35 and 7R | D41 vaults. (**C**) Additional 7R vault types identified. (**D**) Cryo-EM processing workflow for the 7R | D35 vault.

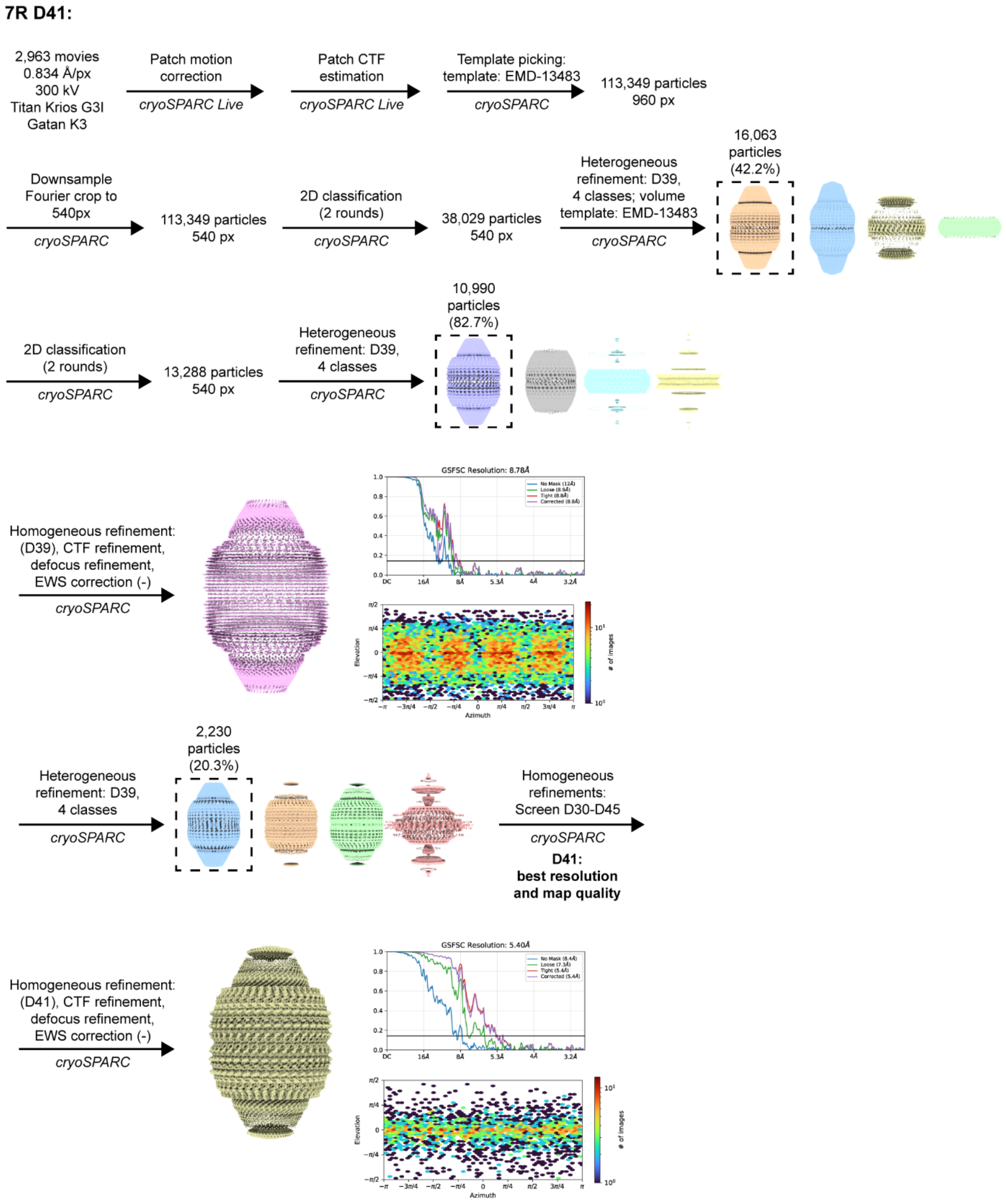

**Fig. S6.**

**Cryo-EM processing workflow for the 7R vaults (Part 2/2).** Cryo-EM processing workflow for the 7R | D41 vault.

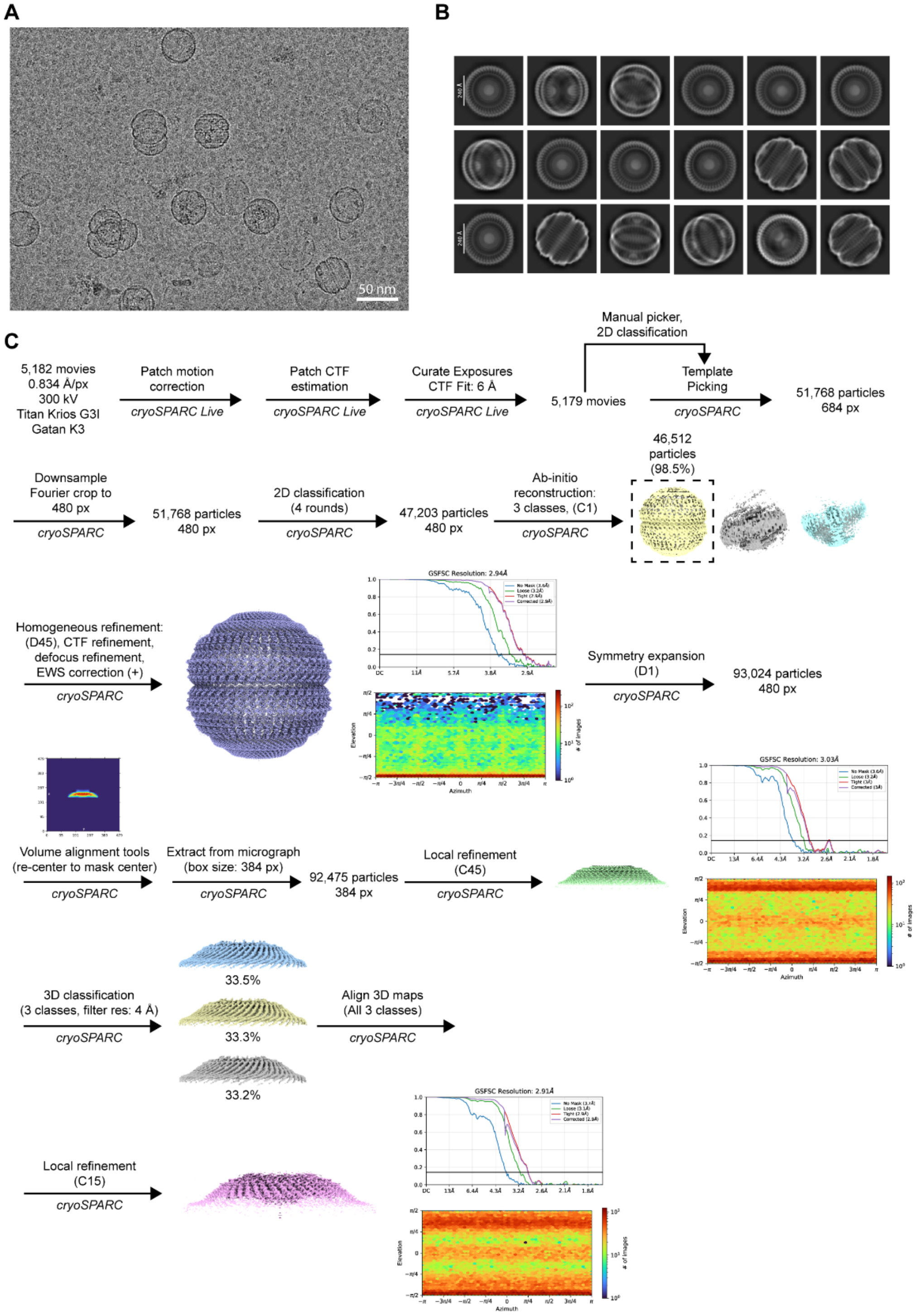

**Fig. S7.**

**Cryo-EM processing workflow for the 6R vault.** (**A**) Representative micrograph. (**B**) Representative 2D class averages. (**C**) Cryo-EM processing workflow for the 6R vault.

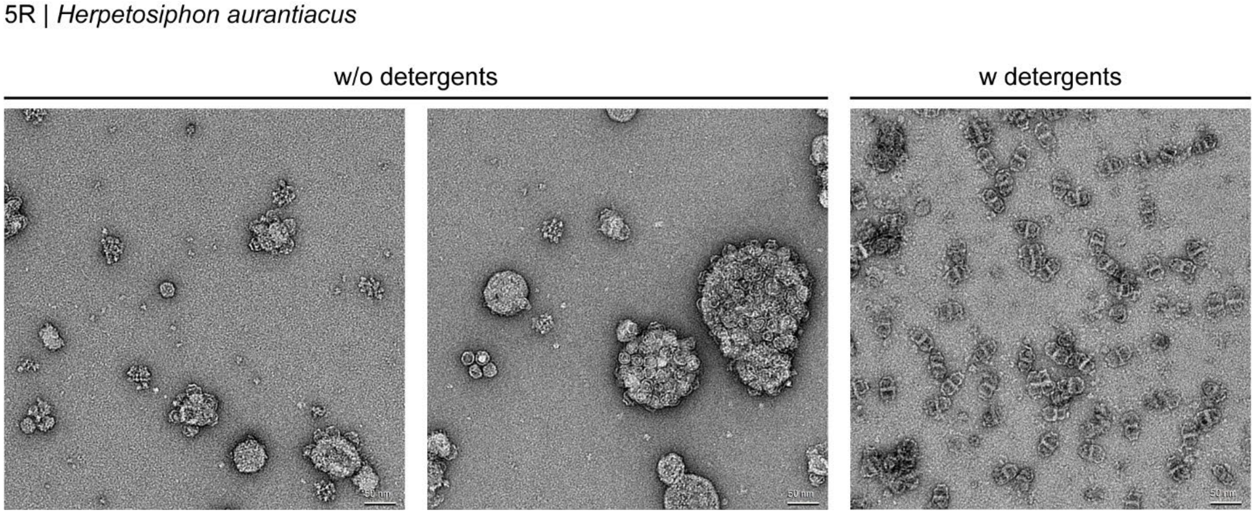

**Fig. S8.**

**5R detergent-dependent sample heterogeneity.** The left two negative stain TEM micrographs show samples purified in the absence of detergent. Half vaults are associated with co-purifying lipid micelles. The right micrograph represents a sample purified in the presence of detergent (0.1% Triton X-100). Half vaults appear joined by a central disk-like density.

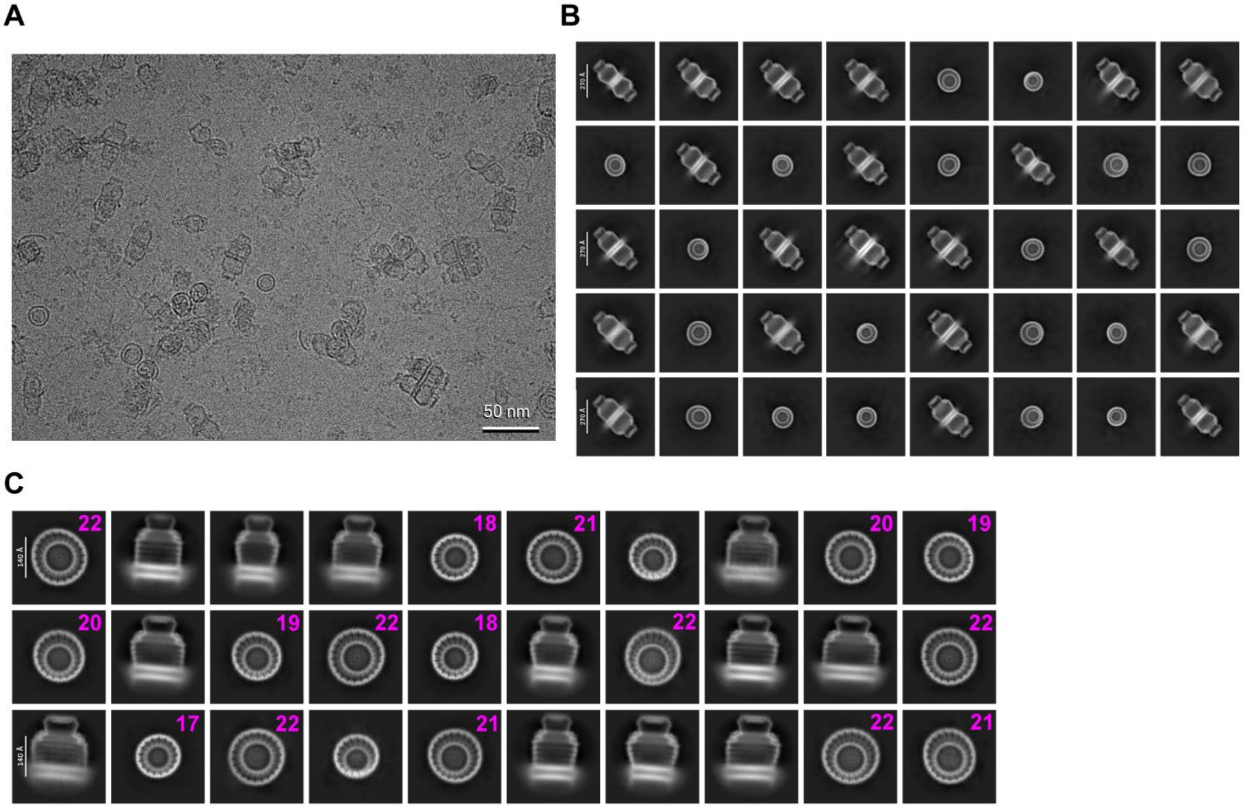

**Fig. S9.**

**5R cryo-EM sample heterogeneity.** (**A**) Representative micrograph. (**B**) Representative 2D class averages of paired 5R half vaults associated with a membrane-like waist density. Various types of half vaults are visible, likely differing in subunit number and symmetry as indicated by top views. (**C**) Representative 2D class averages of single 5R half vaults associated with a waist-associated density. Different types of half vaults are visible with top views showing various numbers of subunits and putative symmetries. Subunit numbers identified in 2D class average top views are shown in pink.

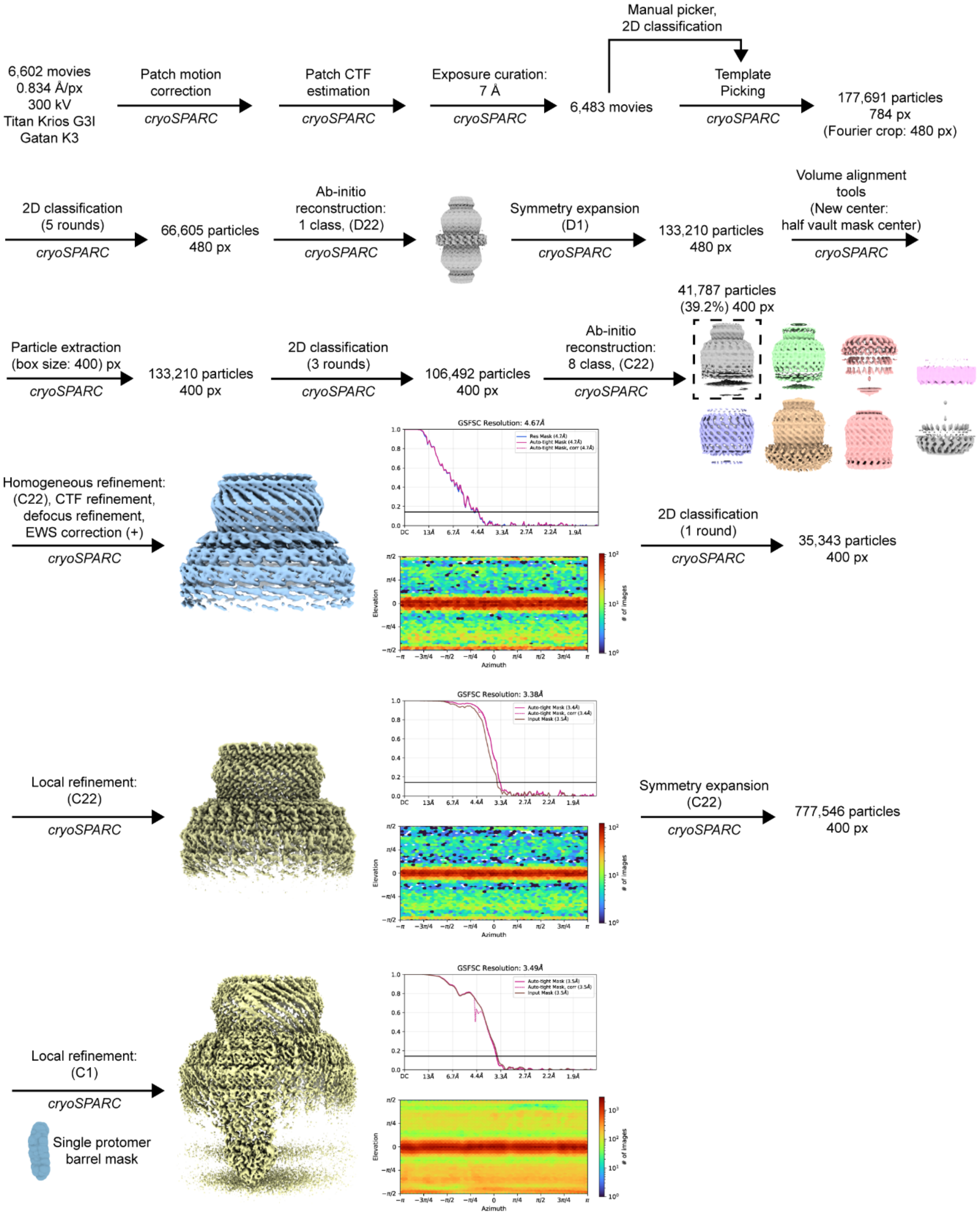

**Fig. S10.**
**Cryo-EM processing workflow for the 5R C22 majority assembly.**

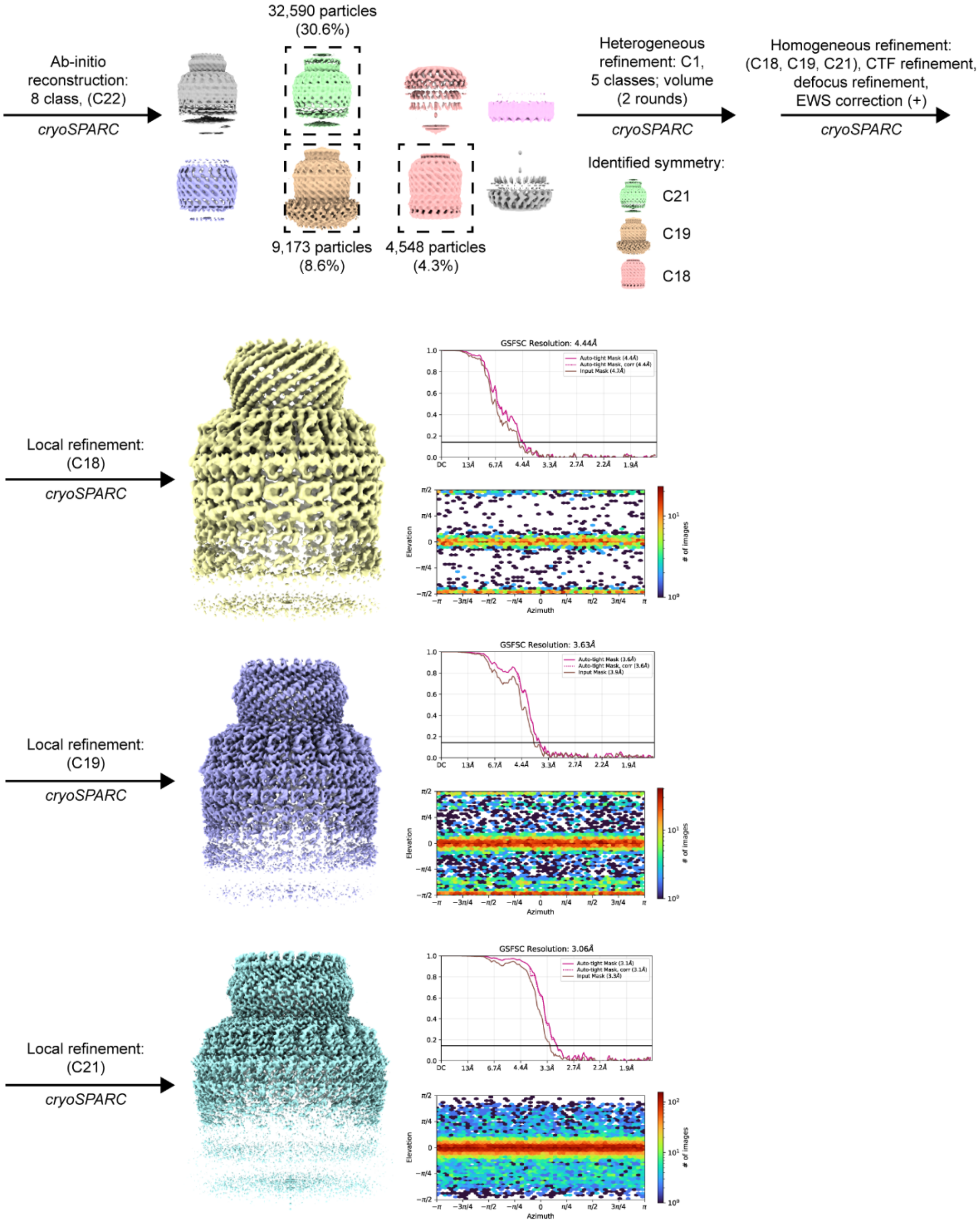

**Fig. S11.**

**Cryo-EM processing workflow for the 5R C21, C19, and C18 assemblies.** Workflow continued from Fig. S10.

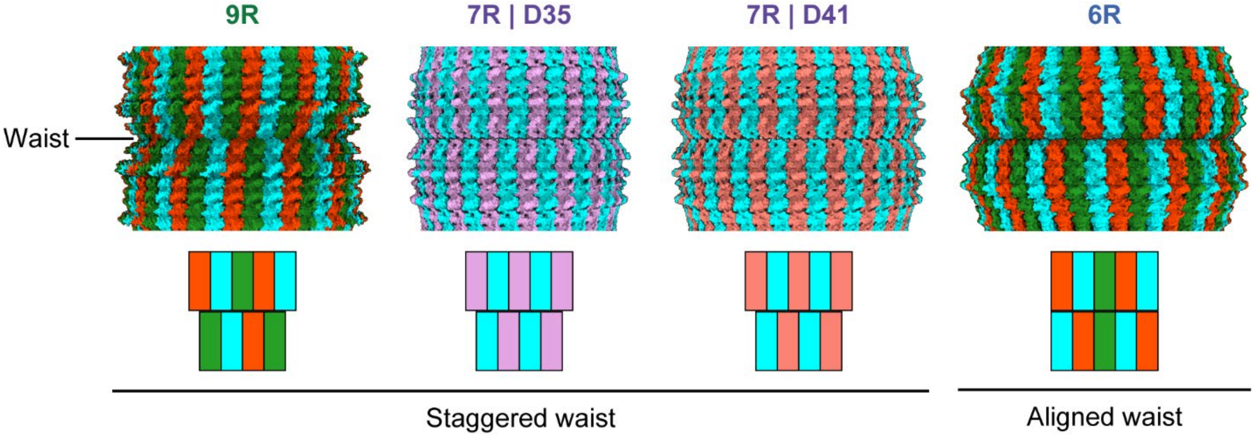

**Fig. S12.**

**Waist analysis and comparison between bacterial vaults.** 9R and 7R vaults show staggered waist interactions between half vaults, very similar to characterized eukaryotic vaults. The 6R vault shows non-staggered aligned waist interactions instead.

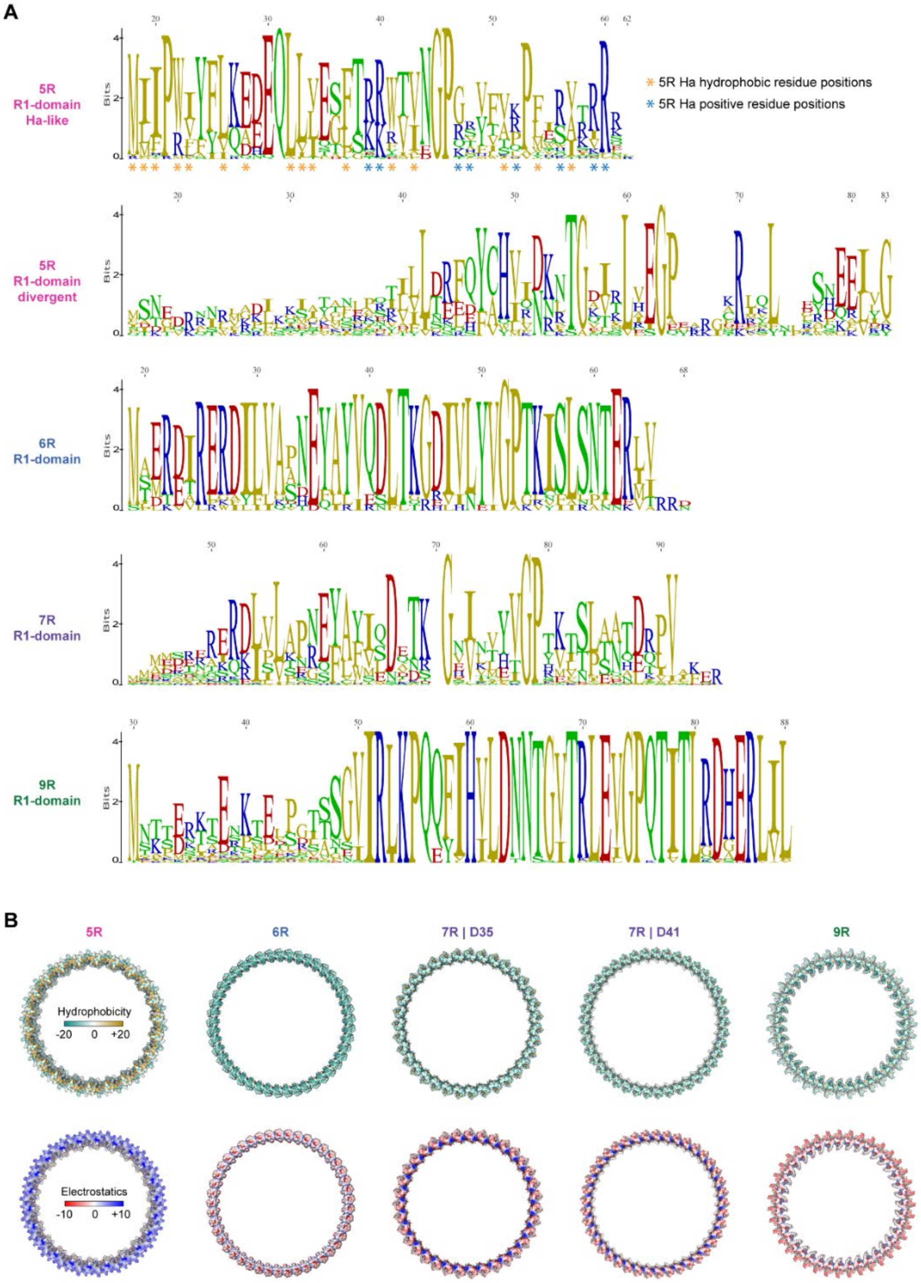

**Fig. S13.**

**R1 sequence and composition analysis.** (**A**) Sequence logos for the different bacterial vault assemblies characterized in this study. Ha-like 5R systems exhibit a characteristic clustering of hydrophobic residues within the first 15 N-terminal residues, not found in other bacterial MVPs. An increased number of positively charged residues can also be found in Ha-like 5R systems. (**B**) Bottom views onto the N-terminal R1 domain ring of bacterial vault assemblies. The 5R | C22 structure is shown. Surfaces are colored by hydrophobicity (top) and electrostatic potential (bottom). The characterized 5R systems exhibit a substantially more hydrophobic and positively charged R1 domain when compared with the other characterized bacterial vaults, likely explaining its waist association with membrane-like material.

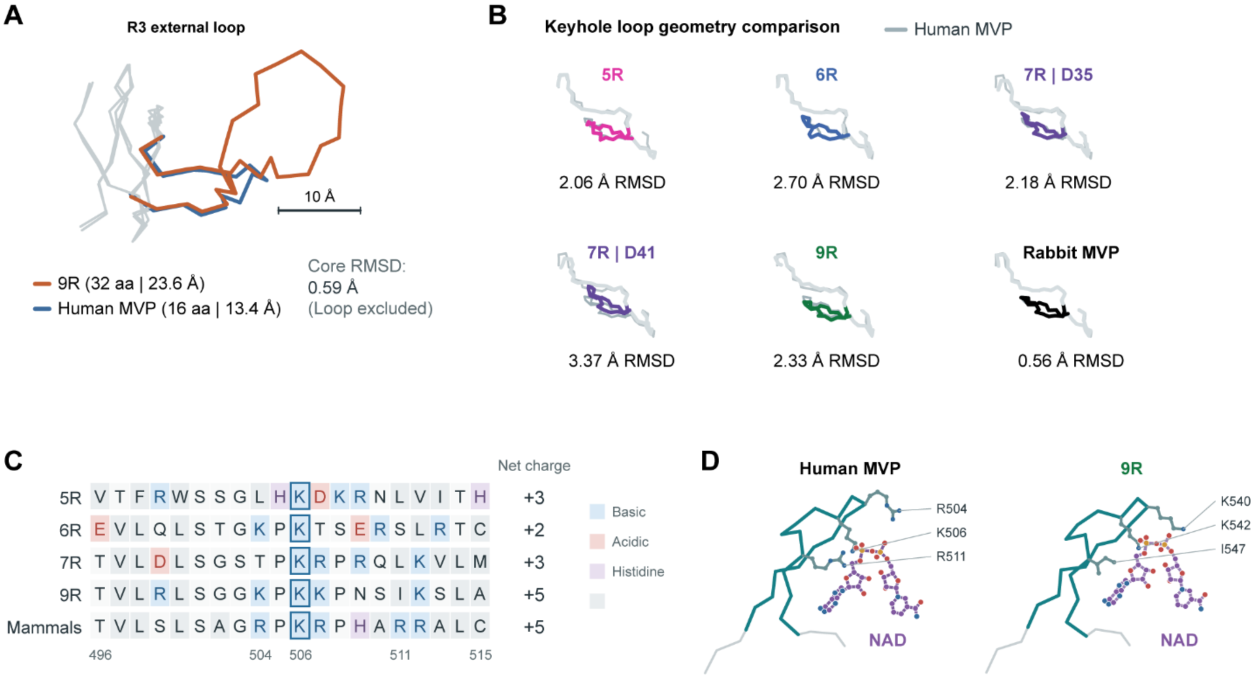

**Fig. S14.**

**Loop analysis and comparison across bacterial and eukaryotic vaults.** (**A**) Structural overlay of the characterized bacterial 9R vault and the Human MVP (PDB ID: 9MXH) highlighting the increased length and projection distance of the external R3 loop. (**B**) Keyhole loop comparison between the characterized bacterial MVPs and eukaryotic MVPs. In general, the conformation of the keyhole loop is mostly conserved across all inspected systems. (**C**) Sequence comparison between keyhole loop residues. (**D**) Schematic comparison of NAD binding between Human MVP and the characterized 9R bacterial MVP. A key phosphate-coordinating residue (R511 in Human MVP) is absent in the bacterial 9R MVP.

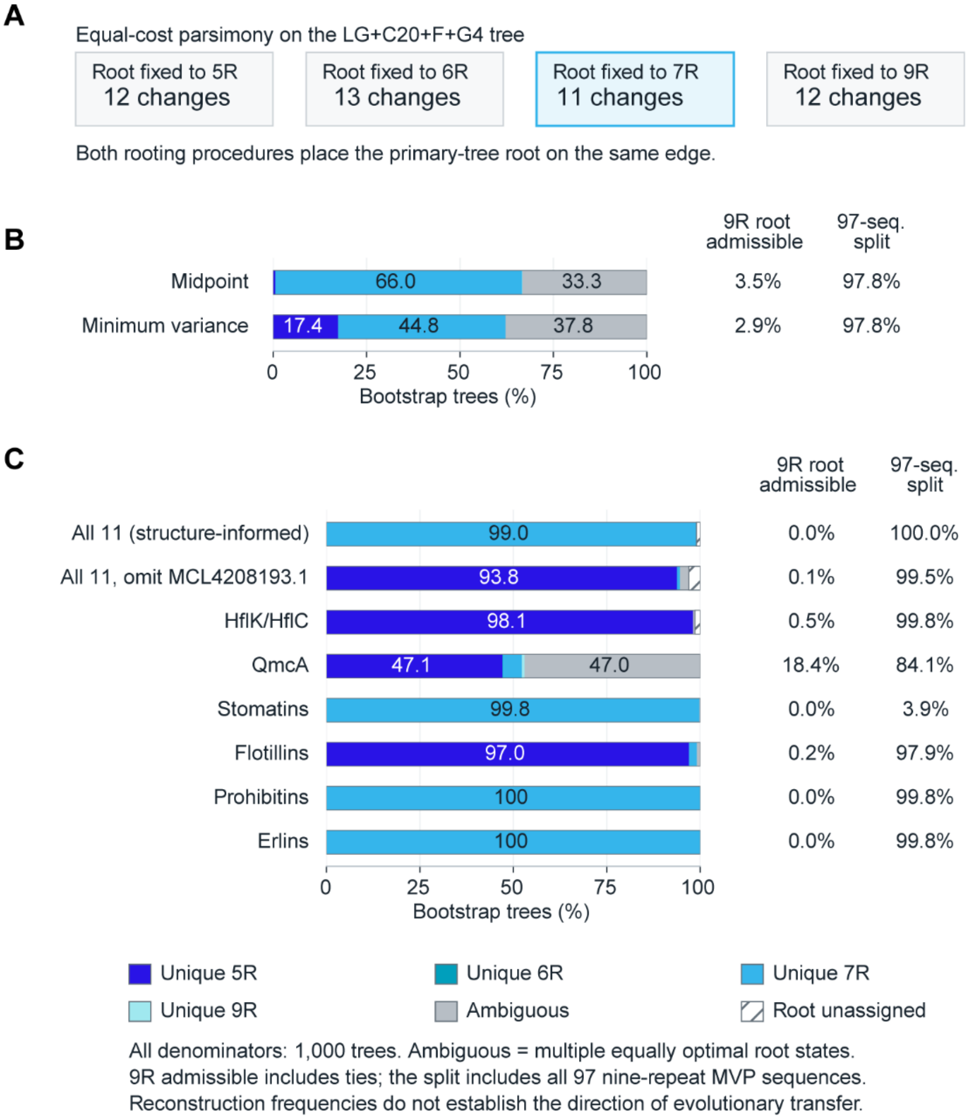

**Fig. S15.**

**Phylogeny construction statistics.** (**A**) Minimum unordered-parsimony costs with the root state fixed on the primary LG+C20+F+G4 tree. Midpoint and minimum-variance roots coincide. (**B**) Root-state outcomes across 1,000 primary bootstrap trees, rooted independently by each procedure. (**C**) Corresponding SPFH-reference analyses under LG+G4, including the pooled references, taxon omission, and individual families. Categories distinguish unique states, tied optima, and unassigned roots. All percentages use 1,000 trees, including unassigned cases. Right columns report 9R-root admissibility, including ties, and the unrooted bipartition containing all 97 nine-repeat MVPs. Outgroup separation is automatic for the single QmcA reference and does not validate its attachment. These frequencies measure sensitivity, not ancestral-state posterior probabilities or transfer direction.

**Table S1.**
Protein sequences of bacterial vault constructs characterized in this study.

| Name | Protein sequence |
| --- | --- |
| 5R \| Ha (A9AUD4) | MIIPWIYYIQADEQLLVESLSRRWTVNGPRRYTARPFERITRRSGLVLGPTEYVYVTDSLTGQERLERGPQLFFPTAYEEIGTTQQALPLKKNQYVRILDRSTGQLRVERGEQSIYLQPNESQIGNIEAGYNIDEHHAVLVRSTTDGQLNLITTPQVFIPTAEQEVIEHRQRILLENHEVVVIKDRDGRYQFRRGSQRDRSFFLEPYTDLVTFRWSSGLHKDKRNLVITHLDIRPKFMWYAFEARTQDNVEIMIDITFFWQLADVEAMIVSTDDAPGDICAHARSAIIQAVSQTSLERFLANFNSIVRDAVIVPEDGFYAERGVKLHSVEVRSITCKDANTQRVLQEIIQETTNRLNRLQKQESENEIKVKQLEGEIVAQETRSRLLELQRRIAQAEAETQGLAEAERVHAFIQGLGAELPISEKLAIFNILRRQEAIASLSQGKAQLYLTPADINLSLEHH |
| 6R \| Pb (UPI002F8BDCB8) | MRAALTSIMTDTRERDILVASNEYAYVQDLTKGDIVLYVGPTKISLSNTERLVDYLNARFVPIRADEGGAVATFVTATSSQYIVLENPPKDPNVKPTKGNNSATELRIGRKIVVPGPASFPLWPGQRARVVDGHALREDEYLVVRIYDEGHDAPIGTERVIRGTDTSFYIPETGLEVIPASGGSYVHKARRLRKGAGLHLRVVKSFEQAAGEAIPAGNYEAGQDVFIADGEGFFFPTSSVEVVSEIKAIPLGEREGIYARDISTGYIATVTGPINYLPDPTRVEVVVRPLDDDRAELYGVPKNTISVRALSIYVPSSFAVLVTAKNKREVVRGPQTRVLDYDEDLEVLQLSTGKPKTSERSLRTCFLQTEGNKVSDVLRLKTADHNEIEVSVSYRVSFVGPDDVRWFNVTDYVGLLCDHAGSLLRAAVRACSIETFYQASTEILRTAILGEKREGEPRTGRHFEENGMWIYDVEILDVRILDPEVQALLGGAQRNAIVADVTRRQELLRLETERLKEQVRRAICDEQAQTMVAEEKRVEKKRAVDLATAESAAAVGSVADQARLVAKEREQDLERKMLEARVAAFRDQMAALAPELVATLKTLGHQQLAAELTKNASPLAILGGESVTDVVERLIGALPIGADSSVRNLLPKTNRSETKPAKNGQ |
| 7R \| Cc (H8MNI3) | MPSTPSTEAIQRISLKNREYAYIEDANRGVVLMEVGPRVLTLEAHLTLVAKERMVEVGAGSWCVVRNPVVRVDGQVALDDFGQARVAVGDREVRVGPKVFPLYPGEELEGDIVPEYVLGVSEALRLRALTAFTDTHVPDAPRRREAGDEWLVRGPGRYVPGESVTVVSLEKARVLKETEYCVILNPVDRATGRVQEGRRKVVSGPDVFFLEPGEALEGDVRRKHVLSELQGLKLQALDDLSENEGGEPRARKAGDTWIVRGPRTYVPSEKVLIHREIAALSLGQGEGLYVRDLRSGKVSLVQGPCQFMPEAHQELHEKRLSPDAEALLGLTPPLPPAEAKDARPPRPMIATEKGDRTRAIVLRIEDNTAVLINDFETNHARVEFGPAKVMLRPYEDVTVLDLSGSTPKRPRQLKVLMLRLGPDFATDLFEVATRDHARLRIKLSYKWQFDVQGDPEKDKAIFRVNDFIGYVCENLASRIRQVAAENEFETFHKNASVLIRRAIFGMDDAGRARKDRLFSENQLRIIDIDIKDIAPVDEKTALKLREAIDTNIQIQLDASRQEAQAAAELKRIRSEEEKQLADIASHRKSEAERQSLIELQNRNHQLETLSRAKVEAEAQLERARVESEEALARAESDARASRIRSEAEAERERLTTQVALERQQRLNDLEVERQSRLAEVEATQFRQRVESLGGGENFVKAVAAQAQAAVVGGLDKVVFLPSGSNLNLFDAMQGLLGPGGQPRLSAHNPPKSPGDTSA |
| 9R \| Ms (UPI0018104AFF) | MHHHHHHHHGGGSGGGSENLYFQGNTSEIKRDNKGETLGISSGIIRLKPQQYIHVIDNNTGITRLEVGPQTITLRDHERLILRPEPMLIVPPRHYCIVANPVLRDEENQPIADPHGQIKLRYGDAEIRFAQEPFPLHPGEELAQDVTRLQVVETNQALRLKALRDFVDIHPNTPLLRGGESESEGQRTNRLAGDEWLFEGPGTYLPRVEVEVVETVKAVVIKPNQALRLITRQSCTDRQGNRRRAGEEWLVRDEGAYLPGVDEQVVSIIHACVLTERKALHLKAKRTFADVFGRQRKAGDEWLVTFEDAEIHIPDVYEEVVGEVEIATLGDREWCIVLDPIDVDGKPQLGMKEVRQGRASFFLHPGESLEGGIQKVYVLSEQEALLLRAKEAFNEGESDNPISHQPGDLWMISGPRDYIPRIEVEVVEKRKAIPLDKNEGIYVRDIQTGELKLVGGPQAYMLSPYEELWEKELSPIVEELVAQNTDPTFDRGMLRSAAMRAAKAEEMEPIRDRTKAVVFHVPQNSAVQIHDYKNRTARTVFGPDLVMLGPDEAFTVLRLSGGKPKKPNSIKSLALLLGPDFMTDVFTVETSDHARLQIQLSYNWYFDIVRHDEQAAAKLFQVPDFVGDACKAIASRVRGVVAGEKFDEFHRNSARIIRQAVFGISEEGRIGDEFRFKTNSLVITNIDIQSVEPIDEATLKSLQKSVQIAIQITTDAQEAAARHDAARIEQEAKARLERQAIVDRSAAESERKNLLELQAENMAIESTGHATAEARAKAESARIQGELAVNLAQQEAEATRIRAEGELAQMTARQEAEFAHTQALSNLEIEKAQRMAEITSVEFREKVEAIGPETLKAMAQAGPEMQAKLLQSLGLQSVLITDGKNPINLFTTAQGLVNPIAAENPQLPGG |

### Table S2.

#### Cryo-EM data collection and refinement statistics for the 9R Ms vault, part 1.

| | 9R-Ms-vault-final-D13<br>Final composite map*<br>(EMD-90457)<br>(PDB 40TE) | 9R-Ms-cap-top-C13<br>(EMD-90456) | 9R-Ms-cap-helices-C39<br>(EMD-90454) |
|---|---|---|---|
| **Data collection and processing** | | | |
| Magnification | 105,000x | 105,000x | 105,000x |
| Voltage (kV) | 300 | 300 | 300 |
| Electron exposure ($e^-/Å^2$) | 49.78 | 49.78 | 49.78 |
| Defocus range (μm) | -0.8 to -1.8 | -0.8 to -1.8 | -0.8 to -1.8 |
| Pixel size (Å) | 0.834 | 0.834 | 0.834 |
| Symmetry imposed | - | C13 | C39 |
| Initial particle images (no.) | - | 59,993 | 60,320 |
| Final particle images (no.) | - | 48,524 | 60,320 |
| Map resolution (Å) | 3.83 | 3.71 | 3.75 |
| FSC threshold | Averaged from constituent maps | 0.143 | 0.143 |
| **Refinement** | | | |
| Initial model used (PDB code) | AlphaFold | - | - |
| Model resolution (Å) | 3.6 | - | - |
| FSC threshold | 0.5 | - | - |
| Map sharpening *B* factor ($Å^2$) | - | 110.1 | 132.7 |
| Model composition | | | |
| Non-hydrogen atoms | 20,402 | - | - |
| Protein residues | 2,589 | - | - |
| Ligands | - | - | - |
| *B* factors ($Å^2$) | | | |
| Protein | 112.33 | - | - |
| Ligands | - | - | - |
| r.m.s. deviations | | | |
| Bond lengths (Å) | 0.007 | - | - |
| Bond angles (°) | 1.132 | - | - |
| Validation | | | |
| MolProbity score | 2.07 | - | - |
| Clashscore | 9.29 | - | - |
| Poor rotamers (%) | 1.61 | - | - |
| Ramachandran plot | | | |
| Favored (%) | 93.57 | - | - |
| Allowed (%) | 5.46 | - | - |
| Disallowed (%) | 0.97 | - | - |

*used for model building and refinement, reported statistics are for one ASU.

**Table S3.**
**Cryo-EM data collection and refinement statistics for the 9R Ms vault, part 2.**

| | 9R-Ms-half-vault-C1 (EMD-90455) | 9R-Ms-1protomer-C1 (EMD-90453) | 9R-Ms-vault-D39 (EMD-90452) |
| --- | --- | --- | --- |
| **Data collection and processing** | | | |
| Magnification | 105,000x | 105,000x | 105,000x |
| Voltage (kV) | 300 | 300 | 300 |
| Electron exposure ($e^-/Å^2$) | 49.78 | 49.78 | 49.78 |
| Defocus range (μm) | -0.8 to -1.8 | -0.8 to -1.8 | -0.8 to -1.8 |
| Pixel size (Å) | 0.834 | 0.834 | 0.834 |
| Symmetry imposed | C1 | C1 | D39 |
| Initial particle images (no.) | 60,318 | 60,318 | 286,070 |
| Final particle images (no.) | 60,318 (C39 symmetry expanded: 2,352,402) | 60,318 (C39 symmetry expanded: 2,352,402) | 30,162 |
| Map resolution (Å) | 4.26 | 3.58 | 6.01 |
| FSC threshold | 0.143 | 0.143 | 0.143 |
| **Refinement** | | | |
| Initial model used (PDB code) | - | - | - |
| Model resolution (Å) | - | - | - |
| FSC threshold | - | - | - |
| Map sharpening *B* factor ($Å^2$) | 141.0 | 127.8 | 432.1 |
| Model composition | | | |
| Non-hydrogen atoms | - | - | - |
| Protein residues | - | - | - |
| Ligands | - | - | - |
| *B* factors ($Å^2$) | | | |
| Protein | - | - | - |
| Ligands | - | - | - |
| r.m.s. deviations | | | |
| Bond lengths (Å) | - | - | - |
| Bond angles (°) | - | - | - |
| Validation | | | |
| MolProbity score | - | - | - |
| Clashscore | - | - | - |
| Poor rotamers (%) | - | - | - |
| Ramachandran plot | | | |
| Favored (%) | - | - | - |
| Allowed (%) | - | - | - |
| Disallowed (%) | - | - | - |

#### Table S4.
#### Cryo-EM data collection and refinement statistics for 7R Cc vaults.

| | 7R-Cc-vault-final-D35*<br>(EMD-90458)<br>(PDB 40TF) | 7R-cc-vault-final-D41*<br>(EMD-90460)<br>(PDB 40TH) |
|---|---|---|
| **Data collection and processing** | | |
| Magnification | 105,000x | 105,000x |
| Voltage (kV) | 300 | 300 |
| Electron exposure ($e^-/Å^2$) | 50.06 | 50.06 |
| Defocus range (μm) | -0.8 to -1.8 | -0.8 to -1.8 |
| Pixel size (Å) | 0.834 | 0.834 |
| Symmetry imposed | D35 | D41 |
| Initial particle images (no.) | 2,785 | 113,349 |
| Final particle images (no.) | 769 | 2,230 |
| Map resolution (Å) | 4.62 | 5.4 |
| FSC threshold | 0.143 | 0.143 |
| **Refinement** | | |
| Initial model used (PDB code) | AlphaFold | AlphaFold |
| Model resolution (Å) | 4.6 | 5.3 |
| FSC threshold | 0.5 | 0.5 |
| Map sharpening *B* factor ($Å^2$) | 44.4 | 147 |
| Model composition | | |
| Non-hydrogen atoms | 4,898 | 4,898 |
| Protein residues | 619 | 619 |
| Ligands | - | - |
| *B* factors ($Å^2$) | | |
| Protein | 314.14 | 315.72 |
| Ligands | - | - |
| r.m.s. deviations | | |
| Bond lengths (Å) | 0.004 | 0.005 |
| Bond angles (°) | 1.020 | 1.052 |
| Validation | | |
| MolProbity score | 2.06 | 2.32 |
| Clashscore | 12.39 | 16.45 |
| Poor rotamers (%) | 0 | 0 |
| Ramachandran plot | | |
| Favored (%) | 92.85 | 87.97 |
| Allowed (%) | 7.15 | 12.03 |
| Disallowed (%) | 0 | 0 |

*reported statistics are for one ASU.

### Table S5.
#### Cryo-EM data collection and refinement statistics for the 6R Pb vault.

| | **6R-Pb-vault-final-D15<br>Final composite map*<br>(EMD-90466)<br>(PDB 40TL)** | **6R-Pb-vault-D45<br>(EMD-90465)** | **6R-Pb-cap-C15<br>(EMD-90464)** |
| --- | --- | --- | --- |
| **Data collection and processing** | | | |
| Magnification | 105,000x | 105,000x | 105,000x |
| Voltage (kV) | 300 | 300 | 300 |
| Electron exposure ($e^-/Å^2$) | 48.94 | 48.94 | 48.94 |
| Defocus range (μm) | -0.8 to -1.8 | -0.8 to -1.8 | -0.8 to -1.8 |
| Pixel size (Å) | 0.834 | 0.834 | 0.834 |
| Symmetry imposed | - | D45 | C15 |
| Initial particle images (no.) | - | 51,768 | 92,475 |
| Final particle images (no.) | - | 46,512 | 92,475 |
| Map resolution (Å) | 2.93 | 2.94 | 2.91 |
| FSC threshold | Averaged from constituent maps | 0.143 | 0.143 |
| **Refinement** | | | |
| Initial model used (PDB code) | AlphaFold | - | - |
| Model resolution (Å) | 3.6 | - | - |
| FSC threshold | 0.5 | - | - |
| Map sharpening *B* factor ($Å^2$) | - | 102.0 | 119.6 |
| Model composition | | | |
| Non-hydrogen atoms | 14,572 | - | - |
| Protein residues | 1,881 | - | - |
| Ligands | - | - | - |
| *B* factors ($Å^2$) | | | |
| Protein | 139.57 | - | - |
| Ligands | - | - | - |
| r.m.s. deviations | | | |
| Bond lengths (Å) | 0.003 | - | - |
| Bond angles (°) | 0.558 | - | - |
| Validation | | | |
| MolProbity score | 1.52 | - | - |
| Clashscore | 6.63 | - | - |
| Poor rotamers (%) | 1.03 | - | - |
| Ramachandran plot | | | |
| Favored (%) | 97.17 | - | - |
| Allowed (%) | 2.61 | - | - |
| Disallowed (%) | 0.21 | - | - |

*used for model building and refinement, reported statistics are for one ASU.

### Table S6.
**Cryo-EM data collection and refinement statistics for 5R Ha half vaults.**

| | 5R-Ha-half-vault-final-C22<br>Final composite map*<br>(EMD-90469)<br>(PDB 40TM) | 5R-Ha-half-vault-C22<br>(EMD-90467) | 5R-Ha-1protomer-C1<br>(EMD-90468) |
|---|---|---|---|
| **Data collection and processing** | | | |
| Magnification | 105,000x | 105,000x | 105,000x |
| Voltage (kV) | 300 | 300 | 300 |
| Electron exposure ($e^-/Å^2$) | 54.60 | 54.60 | 54.60 |
| Defocus range (μm) | -0.8 to -1.8 | -0.8 to -1.8 | -0.8 to -1.8 |
| Pixel size (Å) | 0.834 | 0.834 | 0.834 |
| Symmetry imposed | - | C22 | C1 |
| Initial particle images (no.) | - | 133,210 | 777,546<br>(C22 symmetry expanded) |
| Final particle images (no.) | - | 35,343 | 777,546 |
| Map resolution (Å) | 3.44 | 3.38 | 3.49 |
| FSC threshold | Averaged from constituent maps | 0.143 | 0.143 |
| **Refinement** | | | |
| Initial model used (PDB code) | AlphaFold | - | - |
| Model resolution (Å) | 3.6 | - | - |
| FSC threshold | 0.5 | - | - |
| Map sharpening *B* factor ($Å^2$) | - | 108.2 | 122.1 |
| Model composition | | | |
| Non-hydrogen atoms | 3,634 | - | - |
| Protein residues | 447 | - | - |
| Ligands | - | - | - |
| *B* factors ($Å^2$) | | | |
| Protein | 90.23 | - | - |
| Ligands | - | - | - |
| r.m.s. deviations | | | |
| Bond lengths (Å) | 0.002 | - | - |
| Bond angles (°) | 0.467 | - | - |
| Validation | | | |
| MolProbity score | 1.26 | - | - |
| Clashscore | 3.03 | - | - |
| Poor rotamers (%) | 1.02 | - | - |
| Ramachandran plot | | | |
| Favored (%) | 97.08 | - | - |
| Allowed (%) | 2.92 | - | - |
| Disallowed (%) | 0 | - | - |

*used for model building and refinement, reported statistics are for one ASU.

#### Table S7.
#### Cryo-EM data collection and refinement statistics for 5R Ha half vaults (continued)

| | 5R-Ha-half-vault-final-C18*<br>(EMD-90470)<br>(PDB 40TQ) | 5R-Ha-half-vault-final-C19*<br>(EMD-90471)<br>(PDB 40TR) | 5R-Ha-half-vault-final-C21*<br>(EMD-90472)<br>(PDB 40TS) |
| --- | --- | --- | --- |
| **Data collection and processing** | | | |
| Magnification | 105,000x | 105,000x | 105,000x |
| Voltage (kV) | 300 | 300 | 300 |
| Electron exposure ($e^-/Å^2$) | 54.60 | 54.60 | 54.60 |
| Defocus range (μm) | -0.8 to -1.8 | -0.8 to -1.8 | -0.8 to -1.8 |
| Pixel size (Å) | 0.834 | 0.834 | 0.834 |
| Symmetry imposed | C18 | C19 | C21 |
| Initial particle images (no.) | 133,210 | 133,210 | 133,210 |
| Final particle images (no.) | 3,895 | 12,654 | 38,336 |
| Map resolution (Å) | 4.44 | 3.63 | 3.06 |
| FSC threshold | 0.143 | 0.143 | 0.143 |
| **Refinement** | | | |
| Initial model used (PDB code) | AlphaFold | AlphaFold | AlphaFold |
| Model resolution (Å) | 3.8 | 3.7 | 3.2 |
| FSC threshold | 0.5 | 0.5 | 0.5 |
| Map sharpening *B* factor ($Å^2$) | 66.8 | 76.4 | 87.0 |
| Model composition | | | |
| Non-hydrogen atoms | 3634 | 3607 | 3686 |
| Protein residues | 447 | 443 | 451 |
| Ligands | - | - | - |
| *B* factors ($Å^2$) | | | |
| Protein | 195.21 | 124.17 | 108.82 |
| Ligands | - | - | - |
| r.m.s. deviations | | | |
| Bond lengths (Å) | 0.003 | 0.004 | 0.005 |
| Bond angles (°) | 0.899 | 0.918 | 1.027 |
| Validation | | | |
| MolProbity score | 1.01 | 1.37 | 1.27 |
| Clashscore | 2.34 | 6.66 | 5.15 |
| Poor rotamers (%) | 0 | 0 | 0 |
| Ramachandran plot | | | |
| Favored (%) | 98.88 | 98.64 | 98.89 |
| Allowed (%) | 1.12 | 1.36 | 1.11 |
| Disallowed (%) | - | 0 | 0 |

*reported statistics are for one ASU.

**Table S8.**
**Phylogenetic model statistics.** Completed model comparisons for the common 164-position MVP alignment.

| Run | Model | Log likelihood | BIC | Parameters |
| --- | --- | --- | --- | --- |
| B4 | LG+G4 | -66,663.14 | 140,251.90 | 1358.0 |
| C1 | Q.PFAM+R8 | -66,304.95 | 139,601.82 | 1371.0 |
| C2 | LG+C20+F+G4 | -65,540.36 | 138,205.24 | 1397.0 |
| B5 | LG+G4 | -66,643.73 | 140,213.07 | 1358.0 |

**Table S9.**
**Root-state sensitivity.** All entries are counts out of 1,000. There are no unassigned roots in these two rows. The complete 97-sequence 9R split occurs in 978 trees in each row. Root admissibility includes ties and is a different quantity. On the selected primary tree, midpoint and minimum-variance roots coincide, and the fixed-root costs for 5R/6R/7R/9R are 12/13/11/12.

| Root method | Unique 5R | Unique 6R | Unique 7R | Unique 9R | Tied | 9R admissible |
| --- | --- | --- | --- | --- | --- | --- |
| Midpoint | 6 | 0 | 660 | 1 | 333 | 35 |
| Minimum variance | 174 | 0 | 448 | 0 | 378 | 29 |

**Data S1. (separate file)**

Information on and sequences of the 658 prokaryotic and 22 eukaryotic MVP proteins discovered and used in this study.
